# Magnetite and Siderite Enhance Methane Oxidation Coupled to Metavanadate Reduction via Distinct Pathways

**DOI:** 10.64898/2026.12.26.776825

**Authors:** Siming Chen, Botai Wang, Yiming Jin, Xin Cheng, Qinghao Zhang, Daoyong Zhang, Kaibin Fu, Xiangliang Pan, Baogang Zhang

**Author notes:** Corresponding authors. (S. Chen)., No.29, Xueyuan Road, Haidian District, Beijing, P.R. China.

## Abstract

Substantial amounts of vanadium have already been and are expected to continue releasing into the environment because of unprecedented demand of vanadium in the long-duration energy storage, resulting in its widespread occurrence in natural systems. The biogeochemical cycling of vanadium can serve as a sink for methane via microbial oxidation. Iron oxides are ubiquitous in natural environments and exhibit unique physicochemical properties, including electrical conductivity and electron-donating capacity. Nevertheless, the role of iron oxides in this coupling has yet to be elucidated. This study established microbial community capable of methane oxidation coupled with pentavalent vanadium [V(V)] reduction through long-term acclimation. Further, the V(V)-saturated magnetite and siderite were added into the reactions systems, respectively. The methane consumption and V(V) removal were enhanced in distinctively different metabolic pathways. The magnetite significantly increased charge transfer kinetics, leading to enhanced vanadium redox cycling. Metabolomic analysis indicated that magnetite enhanced riboflavin production and facilitated V(V) reduction via an extracellular electron transfer pathway. By contrast, the siderite proliferated the microbial diversity and established a complex metabolic interaction network. Elucidating the interaction between iron minerals and microbial methane oxidation is crucial to understanding this previously overlooked biogeochemical process in the environment. Beyond carbon dioxide sequestration through iron oxide carbonation, this study reveals an additional pathway of iron oxide–mediated microbial methane oxidation coupled with V(V) reduction, expanding the role of iron minerals in cycling of vanadium, carbon and iron in subterrenean environment.

## 1. Introduction

Methane (CH_4_) is widely distributed across diverse environment, such as subterranean systems, rice paddies and wetland (Yu et al., 2024). Despite its low solubility, the dissolved methane varied from below detection limits to 2.3 mM in the subterranean environments (Rempfert et al., 2017), and can exceed 5 mM in the sediment porewater of the Bothnian Sea (Egger et al., 2015). Moreover, methane concentrations ranging from 0.125 to 0.374 mM have been reported in paddy field soil water at a depth of 5 cm (Nouchi et al., 1994). Notably, iron minerals, especially iron oxides, represent the most abundant metallic oxides in terrestrial systems, resulting in iron-rich scenarios in natural environments (Schwertmann and Taylor, 1989). For example, up to 40 mM Fe^2+^ was detected in the coastal acid sulfate soils (Johnston et al., 2010). The minerals can alter microbial activity, ultimately mediating the biogeochemical cycling of elements (Dong et al., 2022). Specifically, the conductive magnetite could act as cytochrome C surrogate to facilitate the direct interspecies electron transfer (DIET) (Liu et al., 2015). Recent studies found that both anaerobic methane oxidizing archaea and aerobic methanotrophs exhibit extracellular electron transfer mediated by outer membrane cytochrome (McGlynn et al., 2015; Tanaka et al., 2018). Possessing multiheme cytochrome structure, these methanotrophs are capable of reducing metals and electrodes via extracellular electron transfer (EET) pathways (Zhang et al., 2023b). Indeed, the multi-heme c-type cytochrome was speculated to drive anaerobic oxidation of methane coupled with ferrihydrite reduction (Cai et al., 2018). Consequently, where iron minerals co-exist with methane in nature, they likely stimulate microbial methane oxidation by interacting directly with these specialized cytochromes.

Because of the low redox potential of CO_2_/CH_4_ (E^∘^ = - 0.24 V), methane oxidation has been observed to couple with reduction of redox-sensitive substances, such as Cr(VI)/Cr(III) (E^∘^ = + 1.33 V), Fe(III)/Fe(II) (E^∘^ = + 0.77V) (Egger et al., 2015; Lai et al., 2016). Vanadium is a redox sensitive element with multiple oxidation states (e.g., +3, +4, +5), exhibiting high mobility and chemical reactivity (Gustafsson, 2019). Recent studies revealed that microbial pentavalent vanadium [V(V)] reduction can be carried out via enzymatic reaction and EET pathways (Wang et al., 2025a; Wang et al., 2023). Although microbial methane oxidation can be coupled with V(V) reduction (Lai et al., 2018; Zhang et al., 2020), the underlying microbial processes remain poorly understood. Soil methane, amorphous and crystalline iron commonly coexist in the vadose zone, groundwater table fluctuation zone and saturated aquifer (He et al., 2024). Meanwhile, vanadium occurs ubiquitously in groundwater, sediments, and soils as a result of natural geological processes (Huang et al., 2015). In particular, a large quantity of vanadium has been discharged into the environment (Schlesinger et al., 2017). Notably, substantially more vanadium are expected to mobilize from Earth’s crust driven by ever-increasing need in the energy storage (Rogers and Banerjee, 2025). A global scale analysis showed an average of 12.16 to 7800 μg/L vanadium in the surface water and groundwater globally because of anthropogenic activities (Zhang et al., 2023a). For example, 0.443 to 99.1 mg/L vanadium was detected in the mining water at Mustavaara mine, Finland (Zhang et al., 2021). Despite its widespread presence, how iron minerals mediate microbial methane oxidation coupled with V(V) reduction has yet to be investigated.

Because excessive vanadium can cause hazardous impacts on human and plant, reducing and immobilizing the most toxic and mobile vanadium species (i.e., V(V)) is generally recognized as a feasible and cost-effective pathway to mitigate vanadium pollution. This study first established microbial community capable of methane oxidation coupled to V(V) reduction. To rule out the influence of abiotic chemical reactions, the V(V)-saturated magnetite and siderite were amended into the reaction systems, respectively. Microbial community structure and dynamics were elucidated via 16S rRNA gene and shotgun metagenomic sequencing. The speciation and mineralogical composition of vanadium- and iron-containing compounds were characterized. Further, metabolic interaction network was constructed based on metagenomic and metabolomic results. This study enhances our understanding of the complex biogeochemical processes involving iron minerals, methane,vanadium and microorganisms, offering insights for managing vanadium-contaminated environments.

## 2. Materials and Methods

### 2.1. Chemicals and inocula

All chemicals were analytical grade and were purchased from Sinopharm Chemical Reagent Co. Ltd. Landfill and adjacent aquifier ecosystems represent complex anoxic and anaerobic environments enriched in methane-cycling microorganisms, iron minerals and heavy metals (Grossman et al., 2002). Recent studies demonstrated that landfill wastes harbor abundant methane-oxidizing bacteria, including members of *Methylobacter* and *Methylocystis* (Zhang et al., 2026). Sewage sludge and landfill leachates are also characterized by active iron cycling mediated by indigenous iron-oxidizing bacteria. Furthermore, heavy metals can influence microbial metabolic processes and redox transformations. Because iron species were identified as critical environmental factors shaping active methanotrophic communities, landfill-derived microorganisms were selected as a model consortium to investigate methane oxidation in subsurface groundwater systems.

### 2.2. Reaction system setup

The experiment was carried out in 100 mL serum bottle wrapped by aluminum foil. The global scale analysis showed the average vanadium in groundwater varied in a wide range (Zhang et al., 2023a). For example, 13.98 mg/L of vanadium was detected in the shallow water nearby the slag field in Panzhihua, China (Meng et al., 2018). Because V(V) exhibits highest toxicity and mobility among all vanadium species (Gustafsson, 2019), this study amended 10 - 50 mg V(V)/L in the form of NaVO_3_ to simulate metavanadate-laden groundwater. (a) First, to establish a microbial community capable of anaerobic methane oxidation, 5 g of anaerobic sludge collected from a landfill and 80 mL of synthetic groundwater were added. The reaction systems were first sparged with nitrogen gas for 20 minutes, and then flushed with methane gas three times to fill headspace with methane. Then a 60 mL-syringe full of methane was connected to the reactor septum through a needle to maintain methane content in the headspace (Fig. S1). Nine replicates of methane-fed reaction systems (ML) were operated. In addition, reaction systems containing nitrogen gas (NL), autoclave-sterilized inocula (IML) and methane without inoculum (M) were operated as controls, respectively (Table 1). (b) Concurrently, magnetite and siderite were separately amended into the reaction systems to determine their absorption capacity for vanadate and to investigate impacts on the microbial vanadate removal. All iron minerals were grounded to 100 mesh and were verified via X-ray diffraction. Specifically, 2 g iron mineral, 5 g anaerobic sludge sampled from landfill and 100 mL synthetic groundwater were added into the reaction system. Microaerobic conditions were established by purging the reaction system with nitrogen gas for 20 minutes, followed by filling the headspace with nitrogen gas. In addition, no anaerobic sludge was amended in the abiotic controls (Table 1). (c) Once the maximum adsorption capacity was reached in the abiotic control reaction systems, the iron minerals saturated with vanadate were recovered and freeze-dried. Then, 0.5 g magnetite and siderite were amended into the ML reaction systems to establish ML-Mag and ML-S, respectively.

**Table 1.**
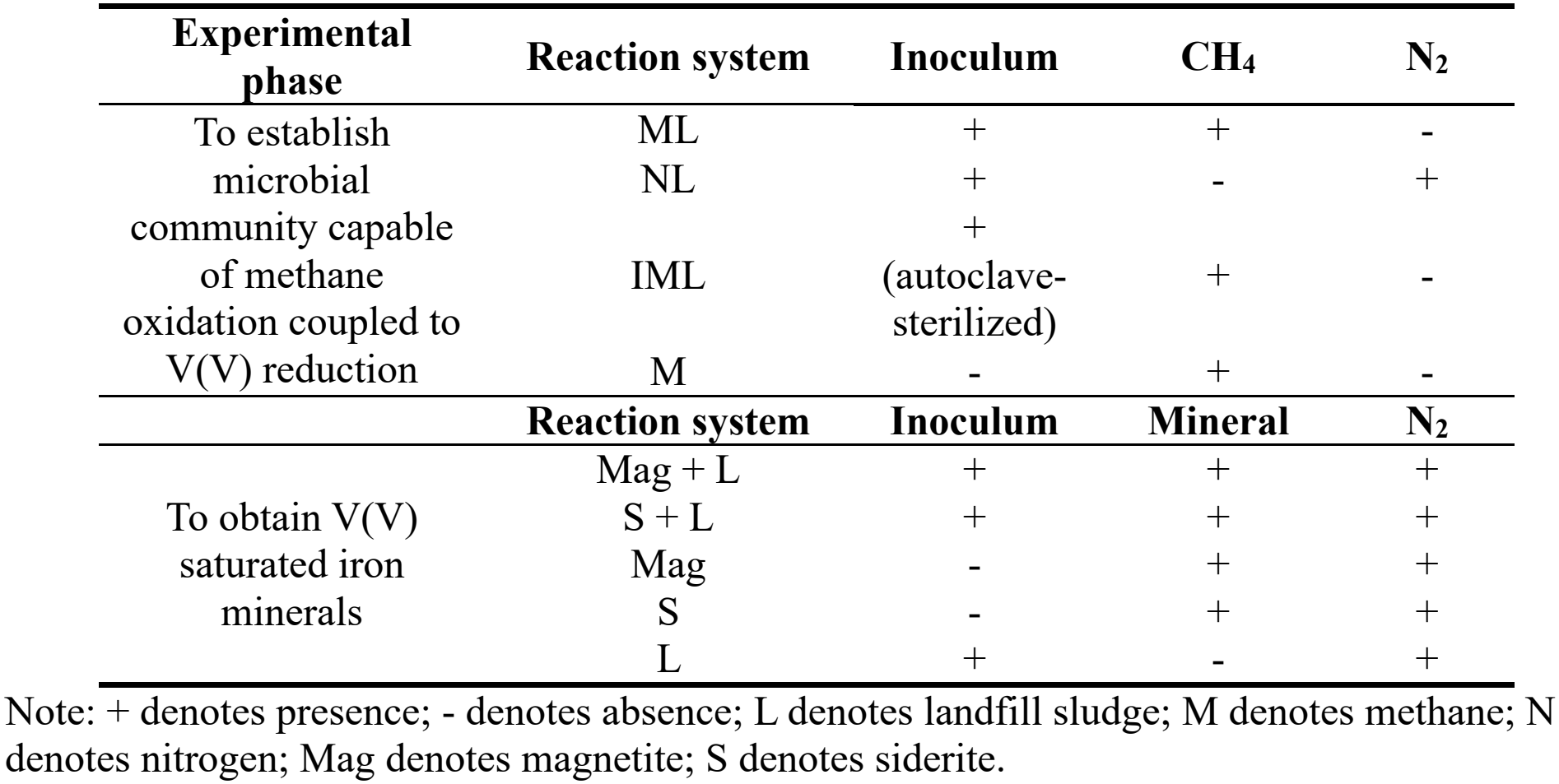
The reaction system setup to establish microbial community capable of methane oxidation coupled to V(V) reduction with different iron minerals, and to obtain V(V) saturated minerals.

### 2.3. Chemical analysis

The liquid samples were filtered using 0.22 μm filter paper prior to analysis. The V(V) was determined with 2-(5-Bromo-2-pyridylazo)-5-(diethylamino) phenol as colorimetric reagent via spectrophotometer (UV2300, Techcomp, China)(Deng et al., 2014). Total dissolved vanadium was analyzed using inductively coupled plasma optical emission spectroscopy (ICP-MS, Prodigy XP, Teledyne Leeman Labs, USA). The extracellular polymeric substances (EPS) were extracted from solid samples as described (Lü et al., 2015). Then the polysaccharide and protein were analyzed with anthrone-sulfuric acid and Folin phenol reagent, respectively (Gaudy, 1962; Lowry et al., 1951). The humic substance was derived by analyzing the absorbance with or without CuSO_4_ in the Lowery reagent (Fr/Olund et al., 1995). The cytochrome C and NADH were determined as described (Kang et al., 2018; Zhao et al., 2017), and then normalized by the volatile suspended solids. The solids were freeze-dried for 48 hours, and then analyzed by X-ray photoelectron spectroscopy (XPS, D/MAX 2500 Pc, Rigaku, Japan) to characterize the valaneces of iron and vanadium. Additionally, the micro-structure and elemental composition were analyzed using a scanning electron microscopy with energy-dispersive X-ray spectroscopy (JEOL JAX-840, Hitach, Japan). Gaseous samples were taken from the reactor headspace at the beginning and end of each batch experiment to determine the content of methane and carbon dioxide using gas chromatograph (7980A, Agilent Technologies, USA). The electrochemical analysis including cyclic voltammetry (CV), electrochemical impedance spectroscopy (EIS) and Tafel measurement were performed using electrochemical workstation (CHI760E, ChenHua, China).

### 2.4. Microbial community and metabolomic analysis

The microbial genomic DNA was extracted from the inoculum and samples by the end of the experiment using FastDNA^TM^ spin kit (MP Biomedicals, CA, USA). The V4 region of 16S rRNA gene was amplified with primer 515F (5′-GTGCCAGCMGCCGG-3′) and 806R (5′-GGACTACHVGGGTWTCTAAT-3′) by Geneamp 9700PCR system (Applied Biosystems, MA, USA). The 16S rRNA amplicons were recovered using AxyPrep™ DNA Gel Extraction Kit (Axygen Scientific, CA, USA) and further quantified with QuantiFluor® ONE dsDNA System (Promega, WI, USA). The library was prepared using TruSeqTM DNA Sample Prep Kit and sequenced at Illumina Miseq System (Illumina, CA, USA). The sequencing results were analyzed as described before (Chen et al., 2023). Briefly, after quality filtering by fastp (v 0.19.6) (Chen et al., 2018) and subsequent paired-end read merging using FLASH3 (v 1.2.7) (Magoč and Salzberg, 2011), an average of 102,610 ± 7,218 sequences was obtained. Relative abundance, beta diversity, and alpha diversity indices were calculated using the QIIME and Mothur software packages, respectively (Caporaso et al., 2010; Schloss et al., 2009). Taxonomic assignment was performed using the RDP Classifier (Wang et al., 2007). The 16S rRNA sequencing data has been deposited in the NCBI Sequence Read Archive (SRA) Database under the accession number PRJNA1386725.

The shotgun metagenomic sequencing was conducted on samples collected from ML, ML-Mag and ML-S to characterize microbial community structure, and sequencing data were processed as described (Yan et al., 2023). Briefly, raw reads were quality-filtered and assembled into contigs using MEGAHIT. Metagenome-assembled genomes (MAGs) were recovered through binning with MetaBAT2 (v2.12.1), CONCOCT (v1.0.0), and MaxBin2 (v2.2.7), and subsequently refined using the bin_refinement module in MetaWRAP (v1.3.0) (Alneberg et al., 2014; Kang et al., 2015; Wu et al., 2016). This workflow yielded 106 high-quality MAGs (≥ 90% completeness and ≤8% contamination). Relative abundances of MAGs across samples were estimated as copies per million reads. Gene prediction was performed with Prodigal (v2.6.3), and taxonomic classification was assigned using GTDB-Tk (v2.1.1) (Chaumeil et al., 2022; Hyatt et al., 2010). Based on the predicted proteomes, a phylogenomic tree was constructed using PhyloPhlAn3 (v3.0.2) and visualized in iTOL (Asnicar et al., 2020; Letunic and Bork, 2021). Functional annotation of MAGs was further conducted using GhostKOALA (Kanehisa et al., 2016).

### 2.5. Metabolomic analysis

The metabolomic analysis was carried out as described (Ren et al., 2022). A liquid sample was added to a 1:1 v/v acetonitrile:methanol solution for metabolite extraction, with L-2-chlorophenylalanine (20 μg/L) used as an internal standard. The mixture was vortexed for 30 seconds, followed by sonication at 5°C and 40 kHz for 30 minutes. Proteins were precipitated by incubation at -20°C for 30 minutes. The mixture was then centrifuged at 13,000 *g* for 15 minutes at 4°C, and the resulting supernatant collected and dried under a nitrogen atmosphere. The dried sample was reconstituted in a 1:1 v/v acetonitrile:water solution, sonicated at 5°C and 40 kHz for 5 minutes, and then centrifuged at 13,000 *g* for 10 minutes at 4°C. The final supernatant was analyzed using a UHPLC-Q Exactive HF-X MS system (ThermoFisher Scientific, MA, USA) equipped with an ACQUITY UPLC HSS T3 column (100 mm × 2.1 mm, 1.8 μm particle size; Waters, MA, USA).A quality control (QC) sample was prepared by pooling aliquots from all samples to represent the entire sample set and was injected every 5-15 samples to assess analytical stability. Mobile phases consisted of Solvent A (water:acetonitrile, 95:5 v/v) and Solvent B (acetonitrile:isopropanol:water, 47.5:47.5:5, v/v/v), both containing 0.1% formic acid. The flow rate was maintained at 0.40 mL/min, and the column temperature was 40°C. Raw data processing, including peak alignment and identification, was performed using Progenesis QI (Waters, MA, USA). Only metabolites detected in at least 80% of the samples were retained. Missing values in the data matrix were imputed using the minimum value strategy. Differential metabolites between the two groups were mapped to their corresponding biochemical pathways through metabolic enrichment and pathway analysis based on the KEGG database.

### 2.6. Statistical analysis

Principal component analysis (PCA) and orthogonal partial least squares discriminant analysis (OPLS-DA) were performed using the ropls R package (Version 1.6.2). The stability of the OPLS-DA model was evaluated using a 7-cycle interactive validation. Metabolites were considered significantly different based on a variable importance in the projection (VIP) score greater than 1 (VIP > 1) obtained from the OPLS-DA model, and a p-value less than 0.05 (*p* < 0.05) generated by a Student’s t-test. The metabolic interaction network was constructed using integrated Network Analysis Pipeline 2.0 (iNAP 2.0) (Peng et al., 2024).

## 3. Results

### 3.1. Microbial methane oxidation coupled with vanadate reduction

Long-term acclimation showed that microbial methane oxidation coupled with vanadate reduction was gradually established (Fig. 1a). Notably, the concentration of vanadate was consistently reduced in the ML over the course of the batch experiment. Specifically, when the vanadate was increased to 50 mg/L, the vanadate removal efficiencies in ML were significantly higher than other reaction systems (*p* < 0.05). Despite of decreasing vanadate removal efficiency at increasing vanadate, the vanadate removal efficiencies reached 60.6 ± 0.64% at the end of 8^th^ batch. Conversely, no change of vanadate was observed in abiotic reaction system M over two batches of experiment, indicating that abiotic chemical vanadate removal by methane oxidation was negligible (Fig. 1b). Although the minor amount of vanadate was observed to decrease in reaction systems amended with autoclave-sterilized inoculum (Fig. 1c), this was presumably attributed to chemical adsorption or reaction with naturally occurring substances in the inoculum. For example, the humic substances could reduce vanadate and immobilize reduced vanadium species (e.g., tetravalent vanadium) (Lu et al., 1998). Moreover, the concentration of total dissolved vanadium was comparable to the V(V) in ML. Meanwhile, despite the presence of V(V) signals likely arising from oxidation during sample handling, XPS analysis of the precipitates revealed characteristic peaks at 515.8 and 524.4 eV corresponding to V(IV) (Fig. 1d) (Silversmit et al., 2004). Further characterization via XRD revealed formation of V_2_O_2_(OH)_3_ (Fig. 1e). In addition, the V(IV) could exist in the form of vanadium phosphates [CaV_2_(PO_4_)_2_(OH)_4_•3H_2_O] at pH neutral condition, as evidenced by the elemental composition (Fig. 1f). Further quantification of gas composition in the headspace revealed that 258.6 ± 1.5 μmol of methane was consumed with 11.9 ± 2.3 μmol of carbon dioxide produced in the 9^th^ batch experiment (Table 2). Multiple lines of evidence implied that microbial consortium capable of methane oxidation coupled with V(V) reduction was established. Based on the energy consumption (Rittmann and McCarty, 2001), a theoretical microbial methane oxidation process was constructed (Table S1). More methane was consumed than predicted based on the measured energy consumption, suggesting that part of the energy was diverted toward microbial biomass synthesis or the accumulation of metabolic intermediates.

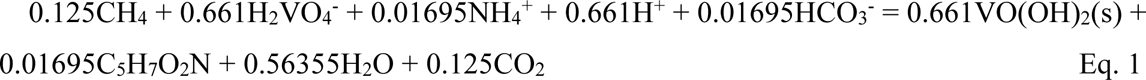

**Figure 1.**
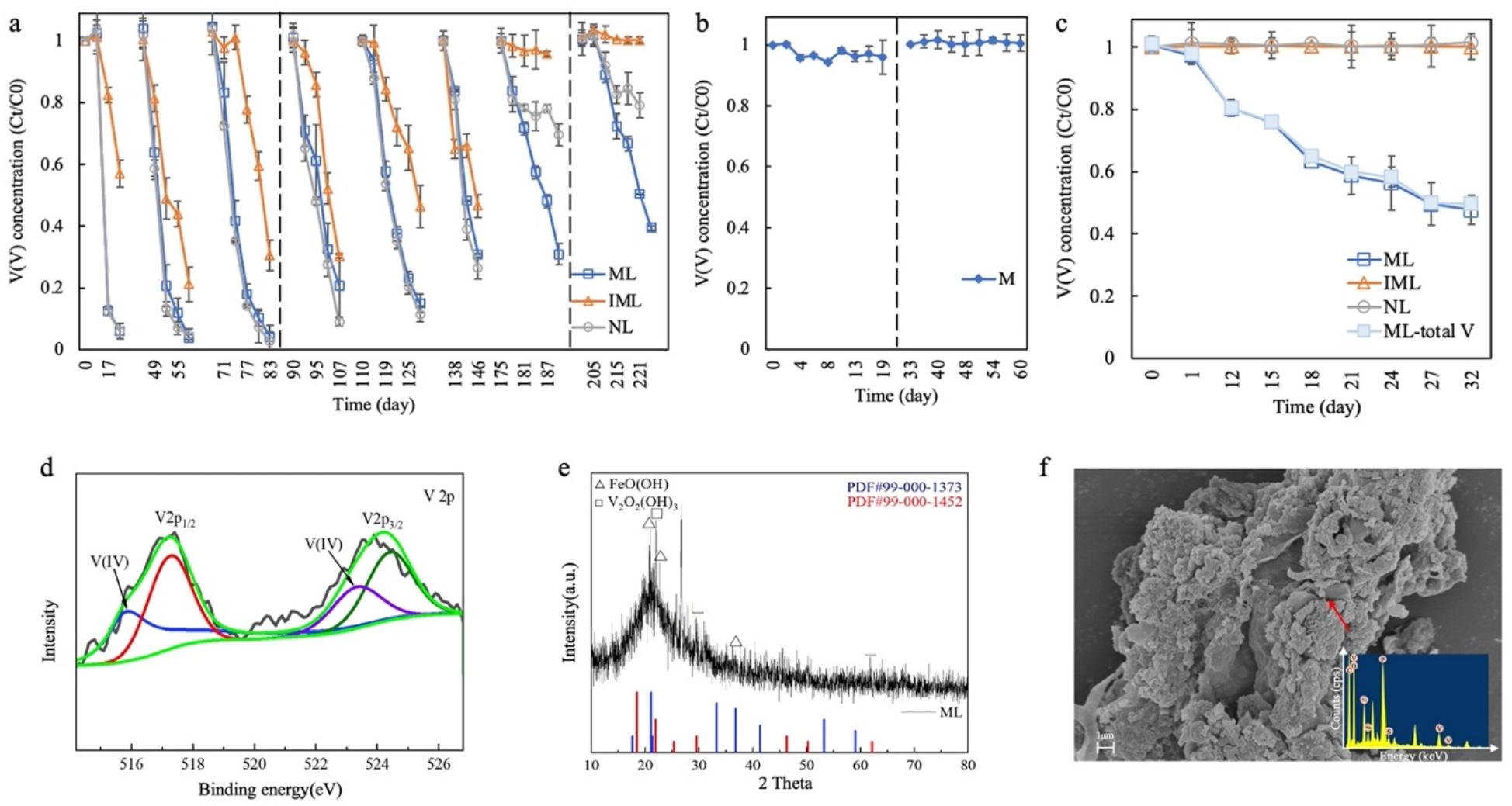
V(V) removal and physiochemical characterization. (a) Removal of V(V) in reaction systems amended with methane (ML) during acclimation. The IML and NL denotes reaction systems with inactivated inoculum, and nitrogen respectively; (b) Removal of V(V) in reaction systems (M) with methane; (c) Removal of V(V) in ML, IML and NL. Removal of total dissolved V in ML. The IML and NL denotes reaction systems with inactivated inoculum, and nitrogen respectively; (d) V 2p XPS spectrum of precipitates in ML; (e) XRD spectrum of precipitates in ML; (f) SEM image and elemental composition of precipitates in ML.

**Table 2.** Change of methane and carbon dioxide at the beginning and the end of the batch experiment.

| Phase | Reaction system | Δmethane in the reaction system headspace (μmol) | Δcarbon dioxide in the reaction system headspace (μmol) |
|---|---|---|---|
| Acclimation | ML | 258.6 | 11.9 |
|  | NL | NA | 0.10 |
|  | IML | 0.03 | 0.68 |
| w/wo iron minerals | ML | 17.4 | 0.18 |
|  | ML-M | 39.3 | 1.28 |
|  | ML-S | 38.3 | 0.29 |

### 3.2. Vanadate removal assisted by iron minerals

Because iron minerals can support both microbial and chemical V(V) reduction (Vessey and Lindsay, 2020; Zhang et al., 2025a), magnetite and siderite were separately amended to reaction systems to investigate their adsorption and reduction of vanadate. The vanadate in abiotic controls was no longer removed after 3 batches, indicating chemical adsorption or reduction have reached equilibria (Fig. 2a). Despite of V(V) removal in reaction systems amended with inoculum, the removal efficiency was significantly lower in biotic systems amended with iron minerals (*p* < 0.05). Notably, in the 7^th^ batch experiment, the removal efficiencies in the biotic reaction systems amended with magnetite and siderite were 65.3 ± 1.2% and 66.9 ± 2.5%, respectively. In addition, the concentration of total dissolved vanadium was almost equivalent to the vanadate in ML (Fig. S2), indicating V(V) was either adsorbed or was reduced to other vanadium species and further precipitated as solids (Liu et al., 2022). Peaks affiliated with Fe(II), Fe(III), V(IV) and V(V) were identified in the XPS spectra (Fig. 2b and 2c). In addition to iron minerals, vanadium-containing compounds including VO(OH)_2_ and V_2_O_2_(OH)_3_ were detected in the XRD spectra (Fig. 2d and 2e). Further, the EDS and XPS analysis of precipitates confirmed the presence of vanadium and iron on the precipitates (Fig. 2f – 2i). Notably, vanadium signals were detected on the surfaces of iron minerals (Fig. 2g(ii) and 2i(ii)), indicating that, besides V(V) reduction and subsequent precipitation, a portion of V(V) was also removed through adsorption.

**Figure 2.**
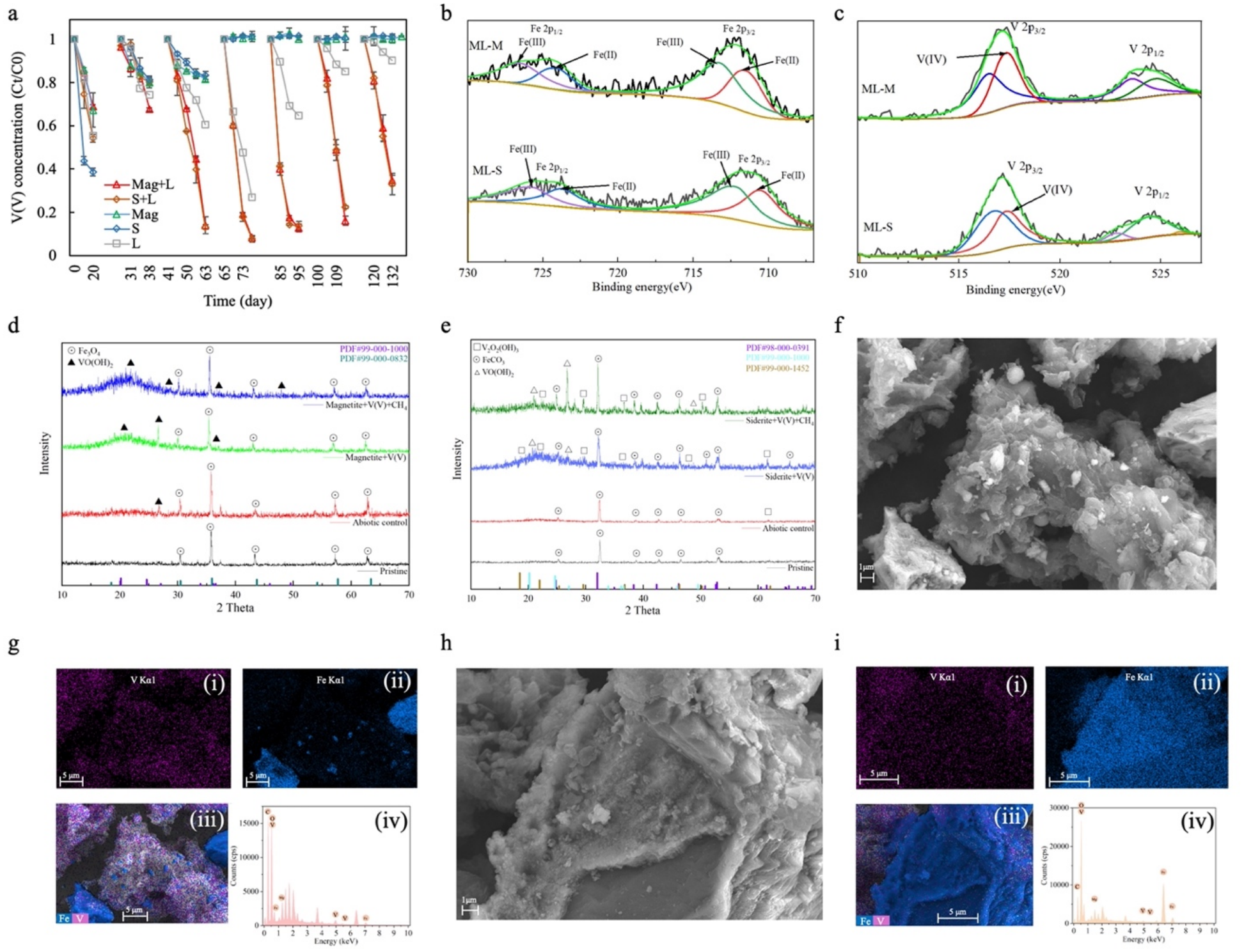
V(V) removal and physiochemical characterization in reaction systems amended with iron minerals. (a) V(V) adsorption in reaction systems amended with magnetite (Mag) and siderite (S). L represents reaction systems with inocula; (b) V 2p XPS spectrum of pristine iron minerals, precipitates in abiotic controls, in biotic reaction systems amended with magnetite and siderite; (c) Fe 2p XPS spectrum of pristine iron minerals, precipitates in abiotic controls, in biotic reaction systems amended with magnetite and siderite; (d) XRD spectrum in biotic reaction systems amended with magnetite and siderite; (e) XRD spectrum in biotic reaction systems ammended with magnete and siderite; (f) SEM image of precipitates in biotic reaction systems amended with magnetite; (g) EDS elemental mapping of vanadium, iron, and vanadium-iron overlays, and corresponding elemental composition of the precipitates; (h) SEM image of precipitates in biotic reaction systems amended with siderite; (i) EDS elemental mapping of vanadium, iron, and vanadium-iron overlays, and corresponding elemental composition of the precipitates (Magnetite/Siderite + V(V) + CH_4_ represent ML reaction systems amended with magnetite and siderite, respectively. Binding energy on the XPS spectra was taken relative to the O1s level at 530.0 eV).

### 3.3. Impact of iron minerals on the microbial methane oxidation coupled with vanadate reduction

To reveal the impact of iron minerals on the microbial methane oxidation coupled with vanadate reduction, the iron minerals were amended into the established reaction system ML. The iron minerals were retrieved from abiotic reaction systems, where the absorption equilibria were reached. In spite of distinct electron donating capacity and conductivity, both magnetite and siderite substantially enhanced vanadate removal (Fig. 3a). Compared to vanadate removal in ML (42.7 ± 5.8%), the removal efficiencies in ML-M and ML-S increased to 68.2 ± 1.7% and 75.6 ± 0.1% at 0.5 g iron minerals addition, respectively. Although further addition of iron minerals did not substantially enhance V(V) removal, the methane consumption increased substantially. In ML, an average of 17.4 ± 1.5 μmol methane was consumed. By contrast, 39.3 ± 0.23 μmol and 38.3 ± 1.0 μmol methane was consumed in ML-M and ML-S after amendment of iron minerals, respectively (Table 2). XPS and XRD spectra showed that V(V) was reduced to V(IV)-containing compounds (e.g., VO(OH)_2,_ V_2_O_2_(OH)_3_) (Fig. 2d and 2e). Recent studies revealed formation of trivalent vanadium during siderite-dependent V(V) bioreduction (Zhang et al., 2025a). In addition, compared with the lumpy iron-containing minerals observed in the magnetite-amended reaction systems, the vanadium and iron signals were more evenly distributed in the siderite-amended reaction systems (Fig. 3b and 3c). The CV curves exhibited distinct redox peaks and enhanced current responses, suggesting the presence of electroactive Fe- and V-associated redox couples. Specifically, the iron mineral amended system revealed reduction peak at -0.3 V that is associated with riboflavin (Fig. 3d) (Roy et al., 2013).

**Figure 3.**
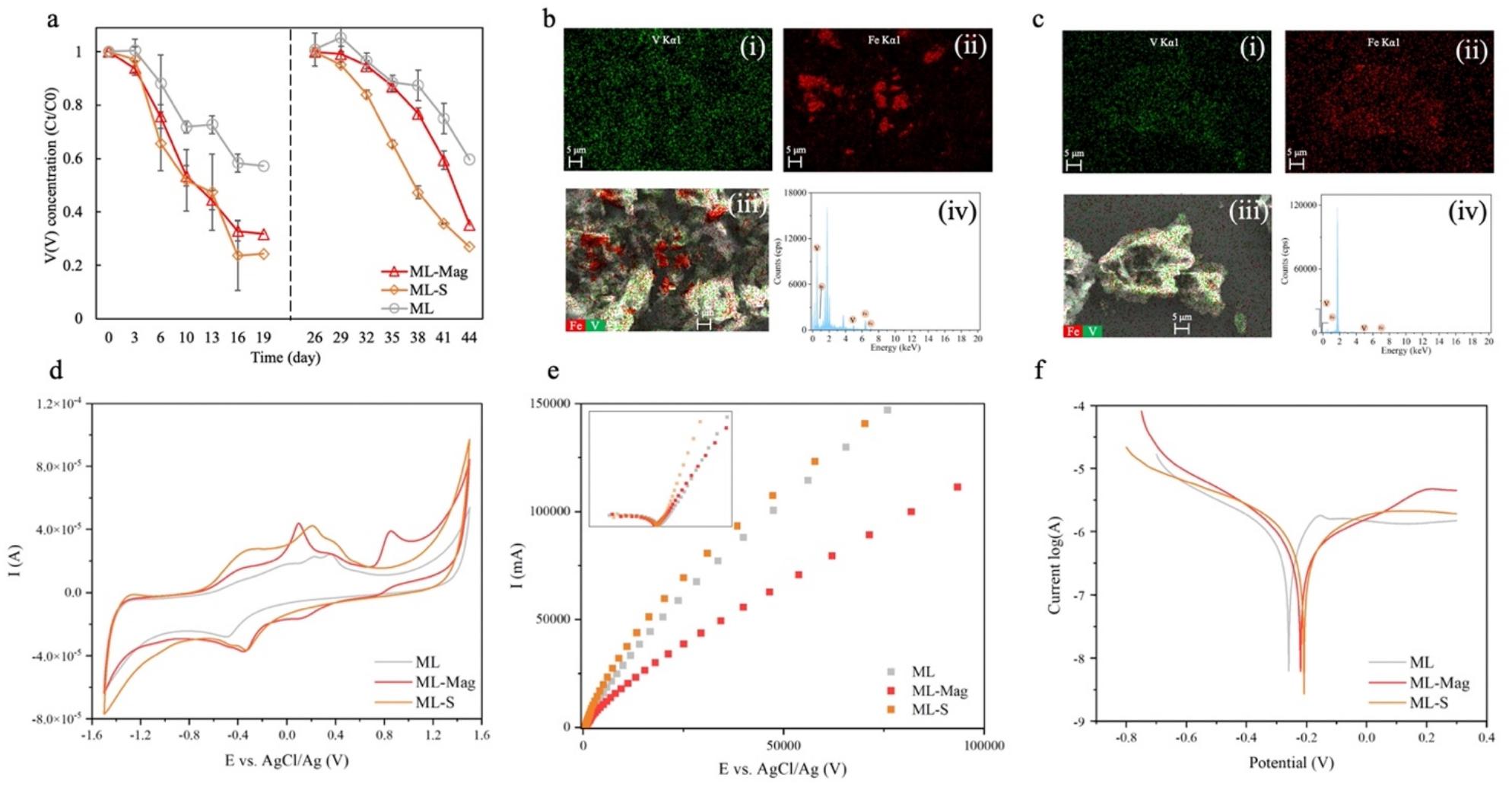
V(V) removal and physiochemical characterization of precipitate from ML, and reaction systems amended with V(V) saturated iron minerals. (a) V(V) removal in ML after amendment of 0.5 g and 1.0 g of magnetite and siderite, which were denoted as ML-M and ML-S, respectively; (b) EDS elemental mapping of vanadium, iron, and vanadium-iron overlays, and corresponding elemental composition of the precipitate in ML-Mag; (c) EDS elemental mapping of vanadium, iron, and vanadium-iron overlays, and corresponding elemental composition of the precipitate in ML-S; (d) Cyclic voltammetry; (e) Electrochemical impedance spectroscopy; (f) Tafel measurement.

Additionally, compared to ML and siderite-amended system, the magnetite not only reduced the charge transfer resistance, but also seems to reduce the intrinsic resistance (Fig. 3e) (Wang et al., 2025b). Further, the higher exchange current densities observed in the Tafel plots for the mineral-modified systems, indicating accelerated charge-transfer kinetics (Fig. 3f). Collectively, the magnetite-amended system showed sharper and stronger redox responses, indicating enhanced electron-transfer capability and more active Fe/V redox cycling. Such results indicated both magnetite and siderite amendment significantly enhanced microbial methane oxidation coupled to vanadate reduction.

### 3.4. Microbial community dynamics

The microbial community structure was studied to elucidate the microbial process. 16S rRNA gene sequencing revealed a significant shift in microbial community after acclimation with methane and V(V) compared with the inoculum (Fig. 4a). Notably, *Thiobacillus*, *Romboutsia* and *Clostridium_sensu_stricto_1* were gradually reduced in reaction systems amended with magnetite (Fig. S3a). By contrast, amending siderite increased the relative abundance of *Thiobacillus* and *Mycobacterium* (Fig. S3b). It should be noted that methanogens were identified (e.g., *Methanoculleus*), with *Methanobacterium* (1.27% ∼ 1.71%) significantly enriched in the microbially mediated methane oxidation coupled to V(V) reduction process (Fig. S3c). Notably, the unclassified_f__Methanomethylophilaceae and RumEn_M2 were substantially increased after amendment of magnetite. The methanogens can transition from methane production to iron reduction especially after addition of ferrihydrite and complex organic matter (Sivan et al., 2016). Microbial community structure and dynamics were further elucidated via shotgun metagenomic sequencing. There are 34, 31 and 41 high-quality MAGs (completeness > 90%, contamination < 10%) retrieved from ML, ML-M and ML-S, respectively (Fig. 4b-d and Table S2). Consistent with 16S rRNA gene sequencing, *Thiobacillus*, *Mycobacterium* and *Sterolibacterium* were identified in the MAGs.

**Figure 4.**
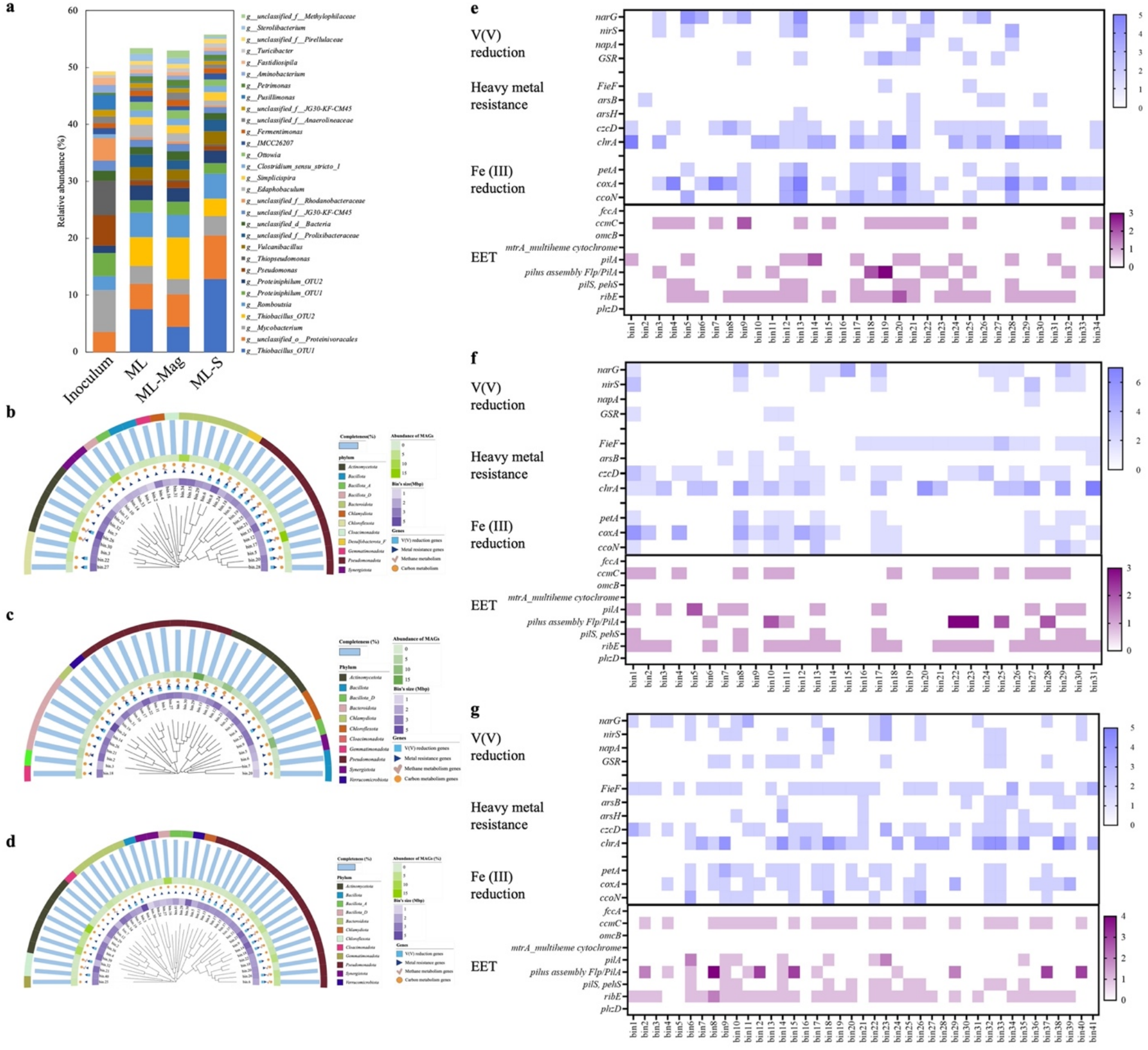
Microbial community structure and functional genes. (a) Top 30 abundant microbial OTUs; Phylogenic tree of high-quality MAGs in (b) ML, (c) ML-Mag, (d) ML-S; Functional genes affiliated with heavy metal resistance, carbon metabolism, extracellular electron transfer, methane oxidation, iron oxidation and reduction in (e) ML, (f) ML-Mag, (g) ML-S.

Further, genes related to the vanadium reduction, heavy metals resistance, Fe(III) reduction and extracellular electron transfer (EET) were screened across all MAGs to reconstruct key microbial pathways (Fig. 4e-g). Despite the incomplete identification of key anaerobic methane oxidation genes (e.g., *mcrA*; Fig. S4), some potential methane oxidizers were identified. The presence of g_UBA6140 within the methylotrophic Methylophilaceae family strongly suggests active methane cycling, during which the UBA6140 acts as a secondary consumer utilizing C1 intermediates (e.g., methanol) generated by primary methanotrophs. Additionally, *Mycobacterium* could be potential aerobic methane oxidizer (Van Spanning et al., 2022), which was present in ML, ML-Mag and ML-S. Moreover, the *Steroidobacter* is found coexisting with methanotrophs (Wigley et al., 2022). Members of the family Parachlamydiaceae exhibited a strong positive correlation along the methane vector (Schweitzer, 2019). In the ML-S, *Methylocystis* and *Nitrosomonas* were identified and contained genes encoding aerobic methane monooxygenase (i.e., pmmoA). Such results suggested methane oxidation was successfully established. Further, Furthermore, the *FieF* gene, which encodes a cation efflux pump, was widely identified across the MAGs following the amendment of iron minerals. Microbes can use electron shuttles (e.g., riboflavin, phenazine) to facilitate extracellular electron transfer and to enhance microbial activity (Ding et al., 2024). Although no genes affiliated with *fccA*, *omcB*, or *mtrA* were identified, *ribE* was highly prevalent among the MAGs, suggesting that riboflavin could mediate syntrophic interactions. Similarly, *Methanobacterium* can oxidize methane and produce intermediates that cross-feed ferrihydrite-reducing microorganisms, during which intermediate-mediated interspecies electron transfer predominates (He et al., 2019). Additionally, amendment of electron shuttle (e.g., phenazine-1-carboxylate) substantially increased ferrous production by methanogenic archaea (Sivan et al., 2016).

### 3.5. Metabolomic analysis

The metabolomic analysis was performed to further identify key metabolites that mediate microbial methane oxidation coupled with V(V) reduction. Principal component analysis revealed that the metabolites were distinctively different among ML and reaction systems amended with iron minerals (Fig. 5a). Compared to the ML, there are 299 and 296 metabolites that were significantly upregulated or downregulated in the reaction systems amended with magnetite and siderite, respectively (Fig. S5). Notably, compared with ML, amending magnetite significantly increased the metabolites including lesopitron, isonicotinylglycine and metoprolol Acid (Fig. 5b). On the other hand, metabolites such as isonicotinylglycine, lesopitron, 8-Hydroxyhyperforin 8,1-hemiacetal were significantly reduced in the reaction systems spiked with siderite. In addition, compared with siderite, magnetite substantially enriched foeniculoside I and thiosemicarbazide. Nevertheless, the alpha-allocryptopine was significantly down-regulated. Notably, riboflavin was significantly produced in the ML-Mag compared with that in the ML-S (*p* < 0.05; Fig. 5c). Although microbial EPS (e.g., polysaccharides, humic substances) could form complexes with V(V) to reduce the toxicity of V(V) (Lai et al., 2018), no significant change of EPS was observed in ML-M and ML-S relative to ML (Fig. 5d). Notably, the cytochrome C in ML-S was significantly lower than that in ML and ML-M, indicating siderite facilitated vanadate removal in distinctively different pathway compared with magnetite (Table S3).

**Figure 5.**
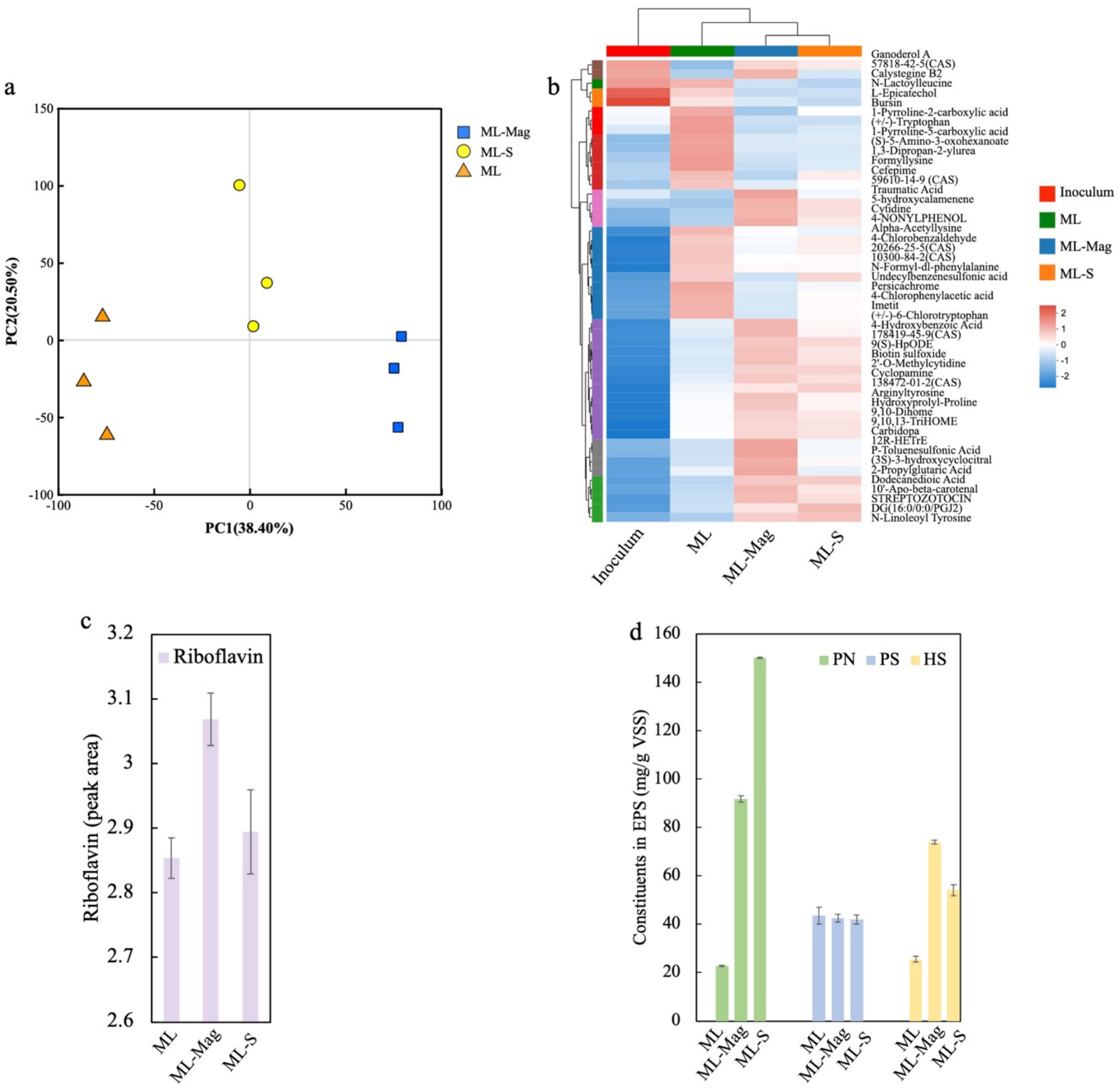
Characterization of metabolites and EPS. (a) Principal component analysis shows metabolites in ML, ML-Mag and ML-SC were distinctly different; (b) Cluster heatmap of metabolites in inoculum, ML, ML-Mag and ML-SC; (c) Riboflavin (d) Concentrations of cytochrome C and NADH; (e) Protein (PN), polysaccharides (PS) and humic acids (HS) in EPS.

The metabolic interaction network was constructed using iNAP 2.0 (Fig. 6). Specifically, metagenomic sequencing data predicted 268, 269, and 290 metabolites in the ML, ML-Mag and ML-S groups, respectively. Cross-referencing these predictions with potential metabolites secreted or overflowed during microbial methane oxidation confirmed the presence of several key substances within the metabolomic profiles (Table S4). Phenylacetic acid, l-arogenate, l-serine, citrate and phenylalanine were significantly produced. Relative to ML, more intermediates were predicted after amendment of iron minerals, resulting in more complex interaction networks. Citrate, succinate and l-malate were speculated to involve in the magnetite-added microbial systems. Whereas, hydrogen, citrate, succinate and L-malate were putatively involved in the siderite-amended reaction systems. Further, potential methane oxidizers and species commonly associated with methane-oxidizing microbial communities were identified in the predicted metabolic interaction network. Consistent with the aforementioned 16S rRNA gene and shotgun metagenomic sequencing profiles, UBA6140 (a genus in *Methylophilaceae*), *Mycobacterium* and *Steroidobacter* were detected in both ML and ML-Mag systems. In particular, magnetite amendment substantially increased microbial hierarchical interaction complexity, as evidenced by microbes (e.g., *Thiobacillus*) acting as both secretors and uptake partners. Interestingly, some of these significantly enriched compounds may undergo subsequent uptake, suggesting dynamic substrate recycling within the community. On the contrary, more genera were identified within the siderite-added system, including potential methane oxidizers (e.g., *Methylocystis*, *Nitrosomonas*), vanadium reducers (e.g., *Sphingopyxis*). In addition, siderite amendment led to an increase in the diversity of detected metabolites (Table S4).

**Figure 6.**
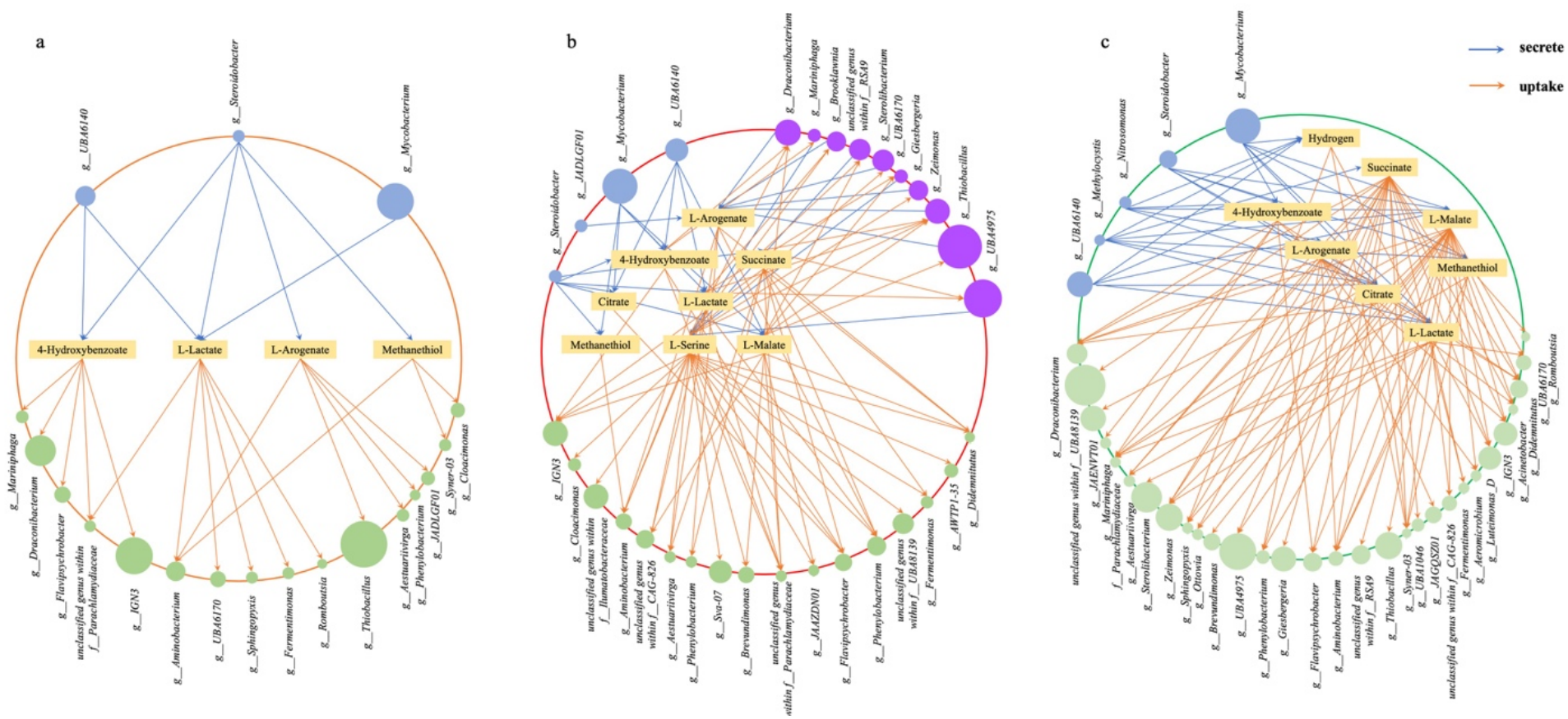
Metabolic interaction network constructed by metabolomic analysis and iNAP 2.0. (a) ML; (b) ML-Mag; (c) ML-S. The size of the node is proportional to the relative abundance of MAGs. The blue nodes represent potential secretor; the green nodes represent potential uptake partners; the purple nodes potentially function as both secretor and uptake partners.

## 4. Discussion

### 4.1. Mineralogical insights into coupled geochemical reactions in natural systems·

With the unprecedented demand of vanadium in metallurgy and energy storage, a vast amount of vanadium is expected to be released into natural systems. Methane and iron minerals commonly coexist in natural environments, such as sediments and groundwater systems. Minerals, in particular iron oxides, can play important roles in shaping microbial ecology and biogeochemical cycling of element (Dong et al., 2022). Nevertheless, different types of minerals exhibit distinct physiochemical properties because of their crystal structures, chemical compositions and surface characteristics (Borch et al., 2010). Magnetite possesses unique semi-conductor behavior and electrical conductivity (Blaney, 2007). These properties enable magnetite to enhance extracellular electron transfer by compensating for the lack of electron transfer functions typically performed by multi-heme c-type cytochromes (Liu et al., 2015). On the other hand, siderite can act as electron donors to support microbial V(V) reduction (Zhang et al., 2025a). In this study, the amendment of magnetite and siderite were observed to enhance microbial methane oxidation coupled to vanadate reduction. Notably, compared with siderite, magnetite substantially reduced charge transfer resistance and increased charge transfer kinetics. Distinctively different metabolic pathways were elucidated based on metagenomic and metabolomic analysis. (1) Compared with ML and ML-S, amendment of magnetite significantly increased riboflavin (*p* < 0.05). Similarly, riboflavin act as highly mobile redox shuttles to accelerate the reduction rate of insoluble Fe(III) oxides, ultimately increasing bioreduction of Cr(VI) (Zhang et al., 2025b). Moreover, riboflavin as a redox mediator, was identified in the reduction of redox-sensitive substances (e.g., As, radionuclides) (Cherkouk et al., 2016; Qiao et al., 2021). Riboflavin can also participate in the dissimilatory iron reduction (Sepúlveda Cisternas et al., 2018). Notably, humic substances and natural organic matter are ubiquitous in natural environments and may further influence these processes by either serving as competitive electron sinks or acting as secondary electron shuttles that synergistically interact with riboflavin, thereby extending the reactive zone beyond the immediate biofilm surface. (2) On the other hand, siderite amendment substantially increased microbial diversity, as evidenced by increased MAGs and the complex metabolic network. This diversification was likely driven by the gradual dissolution of siderite and the sustained release of ferrous iron and carbonate species, which established spatially heterogeneous geochemical microenvironments to favor microbial niche differentiation (Zavarzina et al., 2020). Previous study showed that microbial methane oxidation coupled with V(V) reduction can be carried out in two different pathways (Zhang et al., 2020). Similarly, the addition of siderite stimulated the proliferation of functional genera, including the methane oxidizer (*Methylocystis*) and potential heterotrophic V(V) reducers (e.g., *Thiobacillus*). *Steroidobacter* sp. was found enriched in the heavy metal polluted iron mining site (Hong et al., 2015). Combined metagenomic, metabolomic, and metabolic network analyses revealed that magnetite and siderite play distinct roles in mediating microbial methane oxidation coupled with V(V) reduction.

### 4.2. Implications for geochemical process

Iron oxides can undergo dissolution, reprecipitation, and recrystallization processes (Das et al., 2011; Zavarzina et al., 2020), leading to the formation of secondary minerals and disticnt geochemical processes with co-existing substances. For example, the amendment of magnetite into soil can facilitate As(V) immobilization and polycyclic aromatic hydrocarbons biodegradation, and can even reduce the soil phytotoxicity (Baragaño et al., 2020). The hematite exhibited excellent adsorption of antimony (Yan et al., 2022), while the siderite is an excellent reductant and could reduce many substances, such as Cr(VI), Se(VI) and Hg(II) (Sun et al., 2024). On the other hand, both methane and iron minerals are extensively used in the natural attenuation or bioremediation of contaminated environment. Notably, beyond their use in controlling agricultural eutrophication, metal salts can effectively suppress methane emissions from both soils and ponds (Jäckel and Schnell, 2000; Struik et al., 2024). Methane can also be microbially fermented into various intermediates (e.g., lactate, acetate) especially under microaerobic conditions (Gilman et al., 2015; Kalyuzhnaya et al., 2013), these substances further proliferate heterotrophs and establish microbial symbioses, forming robust syntrophic consortia where methanotrophs act as primary producers that feed cross-feeding metal-reducing populations. The distinct iron mineral-dependent pathways mediating V(V) bioreduction provide new insights into the previously overlooked role of iron minerals in coupling methane oxidation with the biogeochemical cycling of sulfate, Cr(VI), selenate, arsenate, and nitrate. Nevertheless, Fe(II) species can not only reduce chromate, but also can be cycled via dissimilatory iron reduction to promote chromate reduction (Wielinga et al., 2001). This study identified potential Fe(III) reducers, such as *Mycobacterium* sp., which utilizes siderophores for iron reduction (Voskuil et al., 2025). Moreover, since Fe(II) species are capable of abiotically reducing V(V) (Vessey and Lindsay, 2020), it remains possible that Fe(II) generated via microbial reduction serves as an electron shuttle to reduce V(V). Consequently, further investigation is needed to decouple the pathways of dissimilatory iron reduction and subsequent abiotic V(V) reduction. ^57^Fe transmission Mössbauer spectroscopy can also be used to track and characterze iron phases (Notini et al., 2023). Future studies should also leverage advanced molecular tools (e.g., metatranscriptomics, DNA-SIP) to determine in situ metabolite fluxes and identify key functional MAGs. This study substantially advances our understanding of the interplay among methane, iron minerals, and vanadium during microbially mediated biogeochemical processes.

## 5. Conclusions

Although minerals are widely distributed in aquifer media, their impact on microbial methane oxidation coupled to V(V) reduction has yet been investigated. The addition of iron minerals significantly enhanced the removal efficiency of V(V). Siderite outperformed magnetite, with average V(V) removal efficiencies of 75.6% and 68.2%, respectively. Spectroscopic analysis confirmed that vanadium was reduced to V(IV) compounds, indicating that the toxic and mobile V(V) was transformed into a more stable solid phase. Notably, magnetite enhanced the process via extracellular electron transfer, acting as a conductive bridge and upregulating the production of riboflavin. Due to its electron-donating capacity, siderite significantly increased microbial diversity and promoted the formation of a more complex metabolic interaction network. Elucidating these mediating effects and their underlying mechanisms enhanced our understanding of biogeochemical cycling of vanadium linked to methane oxidation.

## Acknowledgement

We gratefully acknowledge financial support from the National Natural Science Foundation of China (NSFC) (No. U24A20623, 42307319, 42677292). We thank the high-performance computing platform of China University of Geosciences Beijing.

## Appendix A. Supplementary material

Energy-balance derivation of stoichiometric reaction equations; Annotation of MAGs; Average concentration of Cytochrome C and NADH; The schematic diagram of reaction system setup; Total dissolved vanadium and V(V) in the reaction systems amended with iron minerals; Microbial community structure based on 16S rRNA gene sequencing; Functional genes affiliated with anaerobic methane oxidation or aerobic methane oxidation; Metabolites in reaction systems that were significantly upregulated and downregulated.

## Notes

### Competing Interest Statement

The authors have declared no competing interest.

## Reference

Alneberg, J., Bjarnason, B.S., De Bruijn, I., Schirmer, M., Quick, J., Ijaz, U.Z., Lahti, L., Loman, N.J., Andersson, A.F. and Quince, C. 2014. Binning metagenomic contigs by coverage and composition. Nature Methods 11(11), 1144–1146.

Asnicar, F., Thomas, A.M., Beghini, F., Mengoni, C., Manara, S., Manghi, P., Zhu, Q., Bolzan, M., Cumbo, F. and May, U. 2020. Precise phylogenetic analysis of microbial isolates and genomes from metagenomes using PhyloPhlAn 3.0. Nature communications 11(1), 2500.

Baragaño, D., Alonso, J., Gallego, J., Lobo, M. and Gil-Díaz, M. 2020. Magnetite nanoparticles for the remediation of soils co-contaminated with As and PAHs. Chemical Engineering Journal 399, 125809.

Blaney, L. 2007. Magnetite (Fe3O4): Properties, synthesis, and applications.

Borch, T., Kretzschmar, R., Kappler, A., Cappellen, P.V., Ginder-Vogel, M., Voegelin, A. and Campbell, K. 2010. Biogeochemical redox processes and their impact on contaminant dynamics. Environmental Science & Technology 44(1), 15–23.

Cai, C., Leu, A.O., Xie, G.-J., Guo, J., Feng, Y., Zhao, J.-X., Tyson, G.W., Yuan, Z. and Hu, S. 2018. A methanotrophic archaeon couples anaerobic oxidation of methane to Fe (III) reduction. The ISME journal 12(8), 1929–1939.

Caporaso, J.G., Kuczynski, J., Stombaugh, J., Bittinger, K., Bushman, F.D., Costello, E.K., Fierer, N., Peña, A.G., Goodrich, J.K. and Gordon, J.I. 2010. QIIME allows analysis of high-throughput community sequencing data. Nature Methods 7(5), 335–336.

Chaumeil, P.-A., Mussig, A.J., Hugenholtz, P. and Parks, D.H. 2022. GTDB-Tk v2: memory friendly classification with the genome taxonomy database. Bioinformatics 38(23), 5315–5316.

Chen, S., Li, J., Li, Z., Li, S. and Zhang, B. 2023. Electrical stimulation promotes synchronous nitrobenzene bio-degradation and vanadate bio-reduction. Chemical Engineering Journal 475, 146119.

Chen, S., Zhou, Y., Chen, Y. and Gu, J. 2018. fastp: an ultra-fast all-in-one FASTQ preprocessor. Bioinformatics 34(17), i884–i890.

Cherkouk, A., Law, G.T., Rizoulis, A., Law, K., Renshaw, J.C., Morris, K., Livens, F.R. and Lloyd, J.R. 2016. Influence of riboflavin on the reduction of radionuclides by Shewanella oneidenis MR-1. Dalton Transactions 45(12), 5030–5037.

Das, S., Hendry, M.J. and Essilfie-Dughan, J. 2011. Transformation of two-line ferrihydrite to goethite and hematite as a function of pH and temperature. Environmental science & technology 45(1), 268–275.

Deng, J., Huang, K., An, L., Hu, C., Ju, S. and Xiao, N. 2014. Cloud point extraction and simultaneous spectrophotometric determination of V (V), Co (II) and Cu (II) ions in water samples by 5-Br-PADAP using partial least squares regression. Journal of Radioanalytical and Nuclear Chemistry 300(2), 835–842.

Ding, J., Guo, Y., Tang, M. and Zhou, S. 2024. Effects of exogenous riboflavin or cytochrome addition on the cathodic reduction of Cr (VI) in microbial fuel cell with Shewanella putrefaciens. Environmental Science and Pollution Research 31(20), 29185–29198.

Dong, H., Huang, L., Zhao, L., Zeng, Q., Liu, X., Sheng, Y., Shi, L., Wu, G., Jiang, H. and Li, F. 2022. A critical review of mineral–microbe interaction and co-evolution: mechanisms and applications. National Science Review 9(10), nwac128.

Egger, M., Rasigraf, O., Sapart, C.l.J., Jilbert, T., Jetten, M.S., Röckmann, T., Van der Veen, C., Bândă, N., Kartal, B. and Ettwig, K.F. 2015. Iron-mediated anaerobic oxidation of methane in brackish coastal sediments. Environmental Science & Technology 49(1), 277–283.

Fr/Olund, B., Griebe, T. and Nielsen, P. 1995. Enzymatic activity in the activated-sludge floc matrix. Applied Microbiology and Biotechnology 43, 755–761.

Gaudy, A. 1962. Colorimetric determination of protein and carbohydrate. Ind. Water Wastes. 7, 17–22.

Gilman, A., Laurens, L.M., Puri, A.W., Chu, F., Pienkos, P.T. and Lidstrom, M.E. 2015. Bioreactor performance parameters for an industrially-promising methanotroph Methylomicrobium buryatense 5GB1. Microbial cell factories 14(1), 1–8.

Grossman, E.L., Cifuentes, L.A. and Cozzarelli, I.M. 2002. Anaerobic methane oxidation in a landfill-leachate plume. Environmental Science & Technology 36(11), 2436–2442.

Gustafsson, J.P. 2019. Vanadium geochemistry in the biogeosphere–speciation, solid-solution interactions, and ecotoxicity. Applied Geochemistry 102, 1–25.

He, Q., Yu, L., Li, J., He, D., Cai, X. and Zhou, S. 2019. Electron shuttles enhance anaerobic oxidation of methane coupled to iron (III) reduction. Science of The Total Environment 688, 664–672.

He, Z., Shen, J., Zhu, Y., Gao, J., Zhang, D. and Pan, X. 2024. Active anaerobic methane oxidation in the groundwater table fluctuation zone of rice paddies. Water Research 258, 121802.

Hong, C., Si, Y., Xing, Y. and Li, Y. 2015. Illumina MiSeq sequencing investigation on the contrasting soil bacterial community structures in different iron mining areas. Environmental Science and Pollution Research 22(14), 10788–10799.

Huang, J.-H., Huang, F., Evans, L. and Glasauer, S. 2015. Vanadium: Global (bio) geochemistry. Chemical Geology 417, 68–89.

Hyatt, D., Chen, G.-L., LoCascio, P.F., Land, M.L., Larimer, F.W. and Hauser, L.J. 2010. Prodigal: prokaryotic gene recognition and translation initiation site identification. BMC bioinformatics 11, 1–11.

Jäckel, U. and Schnell, S. 2000. Suppression of methane emission from rice paddies by ferric iron fertilization. Soil Biology and Biochemistry 32(11-12), 1811–1814.

Johnston, S.G., Keene, A.F., Burton, E.D., Bush, R.T., Sullivan, L.A., McElnea, A.E., Ahern, C.R., Smith, C.D., Powell, B. and Hocking, R.K. 2010. Arsenic mobilization in a seawater inundated acid sulfate soil. Environmental Science & Technology 44(6), 1968–1973.

Kalyuzhnaya, M., Yang, S., Rozova, O., Smalley, N., Clubb, J., Lamb, A., Gowda, G.N., Raftery, D., Fu, Y. and Bringel, F. 2013. Highly efficient methane biocatalysis revealed in a methanotrophic bacterium. Nature Communications 4(1), 2785.

Kanehisa, M., Sato, Y. and Morishima, K. 2016. BlastKOALA and GhostKOALA: KEGG tools for functional characterization of genome and metagenome sequences. Journal of Molecular Biology 428(4), 726–731.

Kang, D., Lin, Q., Xu, D., Hu, Q., Li, Y., Ding, A., Zhang, M. and Zheng, P. 2018. Color characterization of anammox granular sludge: chromogenic substance, microbial succession and state indication. Science of the Total Environment 642, 1320–1327.

Kang, D.D., Froula, J., Egan, R. and Wang, Z. 2015. MetaBAT, an efficient tool for accurately reconstructing single genomes from complex microbial communities. PeerJ 3, e1165.

Lai, C.-Y., Dong, Q.-Y., Chen, J.-X., Zhu, Q.-S., Yang, X., Chen, W.-D., Zhao, H.-P. and Zhu, L. 2018. Role of extracellular polymeric substances in a methane based membrane biofilm reactor reducing vanadate. Environmental Science & Technology 52(18), 10680–10688.

Lai, C.-Y., Zhong, L., Zhang, Y., Chen, J.-X., Wen, L.-L., Shi, L.-D., Sun, Y.-P., Ma, F., Rittmann, B.E. and Zhou, C. 2016. Bioreduction of chromate in a methane-based membrane biofilm reactor. Environmental Science & Technology 50(11), 5832–5839.

Letunic, I. and Bork, P. 2021. Interactive Tree Of Life (iTOL) v5: an online tool for phylogenetic tree display and annotation. Nucleic Acids Research 49(W1), W293–W296.

Liu, F., Rotaru, A.E., Shrestha, P.M., Malvankar, N.S., Nevin, K.P. and Lovley, D.R. 2015. Magnetite compensates for the lack of a pilin-associated c-type cytochrome in extracellular electron exchange. Environmental microbiology 17(3), 648–655.

Liu, H., Chen, S., Lu, J., Li, Q., Li, J. and Zhang, B. 2022. Pentavalent vanadium and hexavalent uranium removal from groundwater by woodchip-sulfur based mixotrophic biotechnology. Chemical Engineering Journal, 135313.

Lowry, O.H., Rosebrough, N.J., Farr, A.L. and Randall, R.J. 1951. Protein measurement with the Folin phenol reagent. J biol Chem 193(1), 265–275.

Lü, F., Zhou, Q., Wu, D., Wang, T., Shao, L. and He, P. 2015. Dewaterability of anaerobic digestate from food waste: relationship with extracellular polymeric substances. Chemical Engineering Journal 262, 932–938.

Lu, X., Johnson, W.D. and Hook, J. 1998. Reaction of vanadate with aquatic humic substances: an ESR and 51V NMR study. Environmental Science & Technology 32(15), 2257–2263.

Magoč, T. and Salzberg, S.L. 2011. FLASH: fast length adjustment of short reads to improve genome assemblies. Bioinformatics 27(21), 2957–2963.

McGlynn, S.E., Chadwick, G.L., Kempes, C.P. and Orphan, V.J. 2015. Single cell activity reveals direct electron transfer in methanotrophic consortia. Nature 526(7574), 531–535.

Meng, R., Chen, T., Zhang, Y., Lu, W., Liu, Y., Lu, T., Liu, Y. and Wang, H. 2018. Development, modification, and application of low-cost and available biochar derived from corn straw for the removal of vanadium (v) from aqueous solution and real contaminated groundwater. RSC advances 8(38), 21480–21494.

Notini, L., Schulz, K., Kubeneck, L.J., Grigg, A.R., Rothwell, K.A., Fantappiè, G., ThomasArrigo, L.K. and Kretzschmar, R. 2023. A new approach for investigating iron mineral transformations in soils and sediments using 57Fe-Labeled minerals and 57Fe Mossbauer spectroscopy. Environmental Science & Technology 57(27), 10008–10018.

Nouchi, I., Hosono, T., Aoki, K. and Minami, K. 1994. Seasonal variation in methane flux from rice paddies associated with methane concentration in soil water, rice biomass and temperature, and its modelling. Plant and Soil 161, 195–208.

Peng, X., Feng, K., Yang, X., He, Q., Zhao, B., Li, T., Wang, S. and Deng, Y. 2024. iNAP 2.0: Harnessing metabolic complementarity in microbial network analysis. iMeta 3(5), e235.

Qiao, J., Li, X., Li, F., Zhong, S. and Chen, M. 2021. Effect of riboflavin on active bacterial communities and arsenic-respiring gene and bacteria in arsenic-contaminated paddy soil. Geoderma 382, 114706.

Rempfert, K.R., Miller, H.M., Bompard, N., Nothaft, D., Matter, J.M., Kelemen, P., Fierer, N. and Templeton, A.S. 2017. Geological and geochemical controls on subsurface microbial life in the Samail Ophiolite, Oman. Frontiers in Microbiology 8, 240795.

Ren, Y., Yu, G., Shi, C., Liu, L., Guo, Q., Han, C., Zhang, D., Zhang, L., Liu, B. and Gao, H. 2022. Majorbio Cloud: A one-stop, comprehensive bioinformatic platform for multiomics analyses. IMeta 1(2), e12.

Rittmann, B.E. and McCarty, P.L. (2001) Environmental biotechnology: principles and applications, McGraw-Hill.

Rogers, B.L. and Banerjee, S. 2025. Mine the gap: Sourcing vanadium for the energy transition. Joule 9(11).

Roy, J.N., Garcia, K.E., Luckarift, H.R., Falase, A., Cornejo, J., Babanova, S., Schuler, A.J., Johnson, G.R. and Atanassov, P.B. 2013. Applied electrode potential leads to Shewanella oneidensis MR-1 biofilms engaged in direct electron transfer. Journal of the Electrochemical Society 160(11), H866–H871.

Schlesinger, W.H., Klein, E.M. and Vengosh, A. 2017. Global biogeochemical cycle of vanadium. Proceedings of the National Academy of Sciences 114(52), 11092–11100.

Schloss, P.D., Westcott, S.L., Ryabin, T., Hall, J.R., Hartmann, M., Hollister, E.B., Lesniewski, R.A., Oakley, B.B., Parks, D.H. and Robinson, C.J. 2009. Introducing mothur: open-source, platform-independent, community-supported software for describing and comparing microbial communities. Applied and Environmental Microbiology 75(23), 7537–7541.

Schweitzer, H.D. (2019) Bacterial and Archaeal Community Diversity In Relation To Organic Carbon Consumption and Sulfate Gradients In The Powder River Basin, Montana State University.

Schwertmann, U. and Taylor, R.M. 1989. Iron oxides. Minerals in soil environments 1, 379–438.

Sepúlveda Cisternas, I., Salazar, J.C. and García-Angulo, V.A. 2018. Overview on the bacterial iron-riboflavin metabolic axis. Frontiers in Microbiology 9, 1478.

Silversmit, G., Depla, D., Poelman, H., Marin, G.B. and De Gryse, R. 2004. Determination of the V2p XPS binding energies for different vanadium oxidation states (V5+ to V0+). Journal of Electron Spectroscopy and Related Phenomena 135(2-3), 167–175.

Sivan, O., Shusta, S. and Valentine, D. 2016. Methanogens rapidly transition from methane production to iron reduction. Geobiology 14(2), 190–203.

Struik, Q., Paranaíba, J.R., Glodowska, M., Kosten, S., Meulepas, B.M., Rios-Miguel, A.B., Jetten, M.S., Lürling, M., Waajen, G. and Nijman, T.P. 2024. Fe (II) Cl2 amendment suppresses pond methane emissions by stimulating iron-dependent anaerobic oxidation of methane. FEMS Microbiology Ecology 100(5), fiae061.

Sun, H., Yao, J., Ma, B., Knudsen, T.S. and Yuan, C. 2024. Siderite’s green revolution: From tailings to an eco-friendly material for the green economy. Science of The Total Environment 914, 169922.

Tanaka, K., Yokoe, S., Igarashi, K., Takashino, M., Ishikawa, M., Hori, K., Nakanishi, S. and Kato, S. 2018. Extracellular electron transfer via outer membrane cytochromes in a methanotrophic bacterium Methylococcus capsulatus (Bath). Frontiers in Microbiology 9, 2905.

Van Spanning, R.J., Guan, Q., Melkonian, C., Gallant, J., Polerecky, L., Flot, J.-F., Brandt, B.W., Braster, M., Iturbe Espinoza, P. and Aerts, J.W. 2022. Methanotrophy by a Mycobacterium species that dominates a cave microbial ecosystem. Nature Microbiology 7(12), 2089–2100.

Vessey, C.J. and Lindsay, M.B. 2020. Aqueous vanadate removal by iron (II)-bearing phases under anoxic conditions. Environmental Science & Technology 54(7), 4006–4015.

Voskuil, M.I., Covey, C.R., Reichlen, M.J., Chatterjee, A., Duerkop, B.A., Dawadi, S., Aldrich, C.C. and Aaring, A. 2025. Mycobactin and clofazimine activity are negatively correlated in mycobacteria. Frontiers in Microbiology 16, 1539139.

Wang, L., Chen, S., Li, R. and Zhang, B. 2025a. Novel metabolic pathways of bioelectrochemical vanadate reduction by Thiobacillus denitrificans without exogenous electron donor supplementation in groundwater. Water Research, 123739.

Wang, L., Chen, S., Wang, S., Li, X. and Zhang, B. 2025b. Microbial electrochemical reduction of chromate in groundwater driven by Thiobacillus denitrificans. Journal of Environmental Chemical Engineering, 119307.

Wang, Q., Garrity, G.M., Tiedje, J.M. and Cole, J.R. 2007. Naive Bayesian classifier for rapid assignment of rRNA sequences into the new bacterial taxonomy. Applied and Environmental Microbiology 73(16), 5261–5267.

Wang, S., Zhang, B., Fei, Y., Liu, H., Zhao, Y. and Guo, H. 2023. Elucidating Multiple Electron-Transfer Pathways for Metavanadate Bioreduction by Actinomycetic Streptomyces microflavus. Environmental Science & Technology 57(48), 19921–19931.

Wielinga, B., Mizuba, M.M., Hansel, C.M. and Fendorf, S. 2001. Iron promoted reduction of chromate by dissimilatory iron-reducing bacteria. Environmental Science & Technology 35(3), 522–527.

Wigley, K., Egbadon, E., Carere, C.R., Weaver, L., Baronian, K., Burbery, L., Dupont, P.Y., Bury, S.J. and Gostomski, P.A. 2022. RNA stable isotope probing and high-throughput sequencing to identify active microbial community members in a methane-driven denitrifying biofilm. Journal of Applied Microbiology 132(2), 1526–1542.

Wu, Y.-W., Simmons, B.A. and Singer, S.W. 2016. MaxBin 2.0: an automated binning algorithm to recover genomes from multiple metagenomic datasets. Bioinformatics 32(4), 605–607.

Yan, L., Chan, T. and Jing, C. 2022. Mechanistic study for antimony adsorption and precipitation on hematite facets. Environmental Science & Technology 56(5), 3138–3146.

Yan, W., Chen, S., Li, M., Liu, S. and Zhang, B. 2023. Genome-resolved metagenomic insight into vanadate and ammonium elimination in sulfur-based autotrophic biosystem. Chemical Engineering Journal 476, 146782.

Yu, L., Jia, R., Liu, S., Li, S., Zhong, S., Liu, G., Zeng, R.J., Rensing, C. and Zhou, S. 2024. Ferrihydrite-mediated methanotrophic nitrogen fixation in paddy soil under hypoxia. ISME communications 4(1), ycae030.

Zavarzina, D.G., Kochetkova, T.V., Chistyakova, N.I., Gracheva, M.A., Antonova, A.V., Merkel, A.Y., Perevalova, A.A., Chernov, M.S., Koksharov, Y.A. and Bonch-Osmolovskaya, E.A. 2020. Siderite-based anaerobic iron cycle driven by autotrophic thermophilic microbial consortium. Scientific Reports 10(1), 21661.

Zhang, B., Fei, Y., Diao, M., Liu, T., Shaheen, S.M., Rinklebe, J.r., Zhou, S., Dong, H. and Ren, Z.J. 2025a. Trivalent Vanadium Precipitation in Siderite-Dependent Vanadate Bioreduction by Denitrifying Bacteria in Groundwater. Environmental Science & Technology 59(32), 17059–17069.

Zhang, B., Jiang, Y., Zuo, K., He, C., Dai, Y. and Ren, Z.J. 2020. Microbial vanadate and nitrate reductions coupled with anaerobic methane oxidation in groundwater. Journal of hazardous materials 382, 121228.

Zhang, B., Zhang, H., He, J., Zhou, S., Dong, H., Rinklebe, J.r. and Ok, Y.S. 2023a. Vanadium in the environment: biogeochemistry and bioremediation. Environmental Science & Technology 57(39), 14770–14786.

Zhang, R., Walder, I. and Leiviskä, T. 2021. Pilot-scale field study for vanadium removal from mining-influenced waters using an iron-based sorbent. Journal of Hazardous Materials 416, 125961.

Zhang, T., Li, H., Wu, Y., Yuan, Y. and Du, Y. 2025b. Enhanced bio-reduction of Cr (VI) using Shewanella putrefaciens CN32 mediated by Fe (III) minerals and riboflavin synergistically. Biodegradation 36(2), 1–14.

Zhang, X., Du, R., Han, L., Zhu, W., Chen, H., Jiang, L. and He, R. 2026. Assessing contribution of anaerobic methane oxidation and its active methanotrophic communities in landfills. Waste Management 223, 115702.

Zhang, X., Joyce, G.H., Leu, A.O., Zhao, J., Rabiee, H., Virdis, B., Tyson, G.W., Yuan, Z., McIlroy, S.J. and Hu, S. 2023b. Multi-heme cytochrome-mediated extracellular electron transfer by the anaerobic methanotroph ‘Candidatus Methanoperedens nitroreducens’. Nature Communications 14(1), 6118.

Zhao, Y., Hsieh, H.-S., Wang, M. and Jafvert, C.T. 2017. Light-independent redox reactions of graphene oxide in water: Electron transfer from NADH through graphene oxide to molecular oxygen, producing reactive oxygen species. Carbon 123, 216–222.

