## Supporting information for "Magnetite and Siderite Enhance Methane Oxidation Coupled to Metavanadate Reduction via Distinct Pathways"


#### Contents of this file

Figures S1 to S5

Tables S1 to S4


[†]Corresponding authors.

Tel.: +86 10 8232 2281; Fax: +86 10 8232 1081.

E-mail: simingc@cugb.edu.cn (S. Chen)

**Table S1**. Proportion of electrons diverted to electron acceptor and to cell synthesis based on overall energy balance. Stoichiometric reaction of microbial methane oxidation coupled to V(V) reduction was determined based on energy reaction (Rittmann and McCarty, 2001).

| Term | Formula/value | Note |
| --- | --- | --- |
| $CH_4$; $R_d$ | $\frac{1}{8}CO_2 + H^+ + e^- = \frac{1}{8}CH_4 + \frac{1}{4}H_2O$ | $\Delta G^{0'}$ = 23.53 kJ/$e^-$ eq |
| V(V); $R_a$ | $H_2VO_4^- + 2H^+ + e^- = VO(OH)_2(s) + H_2O$ | $\Delta G^{0'}$ = -19.47 kJ/$e^-$ eq |
| Cell synthesis; $R_c$ | $\frac{1}{5}CO_2 + \frac{1}{20}NH_4^+ + \frac{1}{20}HCO_3^- + H^+ + e^- = \frac{1}{20}C_5H_7O_2N + \frac{9}{20}H_2O$ | - |
| Pyruvate | - | $\Delta G^{0'}$ = 35.09 kJ/$e^-$ eq |
| $\Delta G_{donor}{}^{0'}/\Delta G_c{}^{0'}$ | CO | Electron donor or carbon source |
| $\Delta G_{pc}$ | $\Delta G_p = \Delta G_{pyruvate}{}^{0'} - \Delta G_c{}^{0'}$ | Energy to synthesis pyruvate from carbon source |
| $\Delta G_{pc}$ | 18.8 kJ/$e^-$ eq when ammonia is nitrogen source | Energy to make cells from intermediates, based on empirically derived number of 3.33 kJ/g cells, $C_5H_7O_2N$ for cells, and 20 $e^-$ transferred per mole cells yields |
| $\Delta G_r$ | $\Delta G_r = \Delta G_{acceptor}{}^{0'} - \Delta G_{donor}{}^{0'}$ | Energy reaction |
| $\varepsilon$ | 0.6 | Energy transfer efficiency, ranges from 0.4 to 0.8 |
| A | $A = -\left[\frac{\frac{\Delta G_p}{\varepsilon^n} + \frac{\Delta G_{pc}}{\varepsilon}}{\varepsilon \Delta G_r}\right] = \frac{f_e^0}{f_s^0}$ | Energy consumption for cell synthesis/ energy produced from donor to acceptor; n = -1 if $\Delta G_{pc} \leq 0$ |
| $f_e^0$ | $f_e^0 = \frac{A}{1 + A}$ | Proportion of electrons flow from electron donor to electron acceptor |
| R | $R = R_d - f_eR_a - f_sR_c$ | Overall energy and synthesis reaction |

**Table S2**. Annotation of MAGs in the ML, ML-Mag and ML-S, respectively.

| ML | bin annotation | ML-Mag | bin annotation | ML-S | bin annotation |
| --- | --- | --- | --- | --- | --- |
| bin.1 | *g__JAAZDN01* | bin.1 | *g__Steroidobacter* | bin.1 | *g__Draconibacterium* |
| bin.10 | *g__Syner-03* | bin.10 | *g__Aestuariivirga* | bin.10 | *g__Sterolibacterium* |
| bin.11 | *g__Aminobacterium* | bin.11 | *g__Phenylobacterium* | bin.11 | *g__Sphingopyxis* |
| bin.12 | *g__UBA6140* | bin.12 | *g__Mycobacterium* | bin.12 | *g__AWTP1-35* |
| bin.13 | *g__Steroidobacter* | bin.13 | *g__UBA6140* | bin.13 | *g__Methylocystis* |
| bin.14 | *g__UBA4975* | bin.14 | *g__Mariniphaga* | bin.14 | *g__Ottowia* |
| bin.15 | *g__Flavipsychrobacter* | bin.15 | *g__Brooklawnia* | bin.15 | *g__Brevundimonas* |
| bin.16 | *unclassified genus within f__Parachlamydiaceae* | bin.16 | *g__Sva-07* | bin.16 | *g__UBA4975* |
| bin.17 | *g__Thiobacillus* | bin.17 | *g__Brevundimonas* | bin.17 | *g__Phenylobacterium* |
| bin.18 | *g__Aestuariivirga* | bin.18 | *unclassified genus within f__RSA9* | bin.18 | *g__Giesbergeria* |
| bin.19 | *g__Brevundimonas* | bin.19 | *unclassified genus within f__Parachlamydiaceae* | bin.19 | *g__Flavipsychrobacter* |
| bin.2 | *g__Alectryobacillus* | bin.2 | *g__IGN3* | bin.2 | *unclassified genus within f__UBA8139* |
| bin.20 | *g__Zeimonas* | bin.20 | *g__JAAZDN01* | bin.20 | *g__Nitrosomonas* |
| bin.21 | *g__Luteimonas_D* | bin.21 | *g__Flavipsychrobacter* | bin.21 | *g__JADLGF01* |
| bin.22 | *g__UBA6170* | bin.22 | *g__Phenylobacterium* | bin.22 | *g__Sterolibacterium* |
| bin.23 | *g__AWTP1-35* | bin.23 | *unclassified genus within f__UBA8139* | bin.23 | *g__Steroidobacter* |
| bin.24 | *g__Trichlorobacter* | bin.24 | *g__Draconibacterium* | bin.24 | *g__Aminobacterium* |
| bin.25 | *g__Phenylobacterium* | bin.25 | *g__UBA6170* | bin.25 | *unclassified genus within f__RSA9* |
| bin.26 | *g__Mycobacterium* | bin.26 | *g__Fermentimonas* | bin.26 | *g__Thiobacillus* |
| bin.27 | *g__JADLGF01* | bin.27 | *g__Giesbergeria* | bin.27 | *g__Syner-03* |
| bin.28 | *g__Giesbergeria* | bin.28 | *g__AWTP1-35* | bin.28 | *g__UBA1046* |
| bin.29 | *g__Fermentimonas* | bin.29 | *g__Thiobacillus* | bin.29 | *g__JAGQSZ01* |
| bin.3 | *g__UBA6170* | bin.3 | *g__Cloacimonas* | bin.3 | *g__Mariniphaga* |
| bin.30 | *g__Mycobacterium* | bin.30 | *g__Sterolibacterium* | bin.30 | *unclassified genus within f__CAG-826* |
| bin.31 | *g__Cloacimonas* | bin.31 | *g__Didemnitutus* | bin.31 | *g__Fermentimonas* |
| bin.32 | *g__JAGQSZ01* | bin.4 | *unclassified genus within f__Ilumatobacteraceae* | bin.32 | *g__Aeromicrobium* |
| bin.33 | *g__Romboutsia* | bin.5 | *g__UBA4975* | bin.33 | *g__Luteimonas_D* |
| bin.34 | *g__IGN3* | bin.6 | *g__Aminobacterium* | bin.34 | *g__IGN3* |
| bin.4 | *unclassified genus within f_RSA9* | bin.7 | *unclassified genus within f__CAG-826* | bin.35 | *g__Acinetobacter* |
| bin.5 | *g__Sterolibacterium* | bin.8 | *g__Zeimonas* | bin.36 | *g__Sva-07* |
| bin.6 | *g__Mariniphaga* | bin.9 | *g__JADLGF01* | bin.37 | *g__Brevundimonas* |
| bin.7 | *g__JAENVT01* | | | bin.38 | *g__Didemnitutus* |
| bin.8 | *g__Draconibacterium* | | | bin.39 | *g__Mycobacterium* |
| bin.9 | *g__Sphingopyxis* | | | bin.4 | *g__JAENVT01* |
| | | | | bin.40 | *g__UBA6170* |
| | | | | bin.41 | *g__Romboutsia* |
| | | | | bin.5 | *unclassified genus within f__Parachlamydiaceae* |
| | | | | bin.6 | *g__UBA6140* |
| | | | | bin.7 | *g__Cloacimonas* |
| | | | | bin.8 | *g__Aestuariivirga* |
| | | | | bin.9 | *g__Zeimonas* |

**Table S3.** Average concentration of Cytochrome C and NADH in reaction systems.

| | **Inoculum** | **ML** | **ML-M** | **ML-S** |
| --- | --- | --- | --- | --- |
| Cytochrome C | 0.1 | 1.1 | 3.1 | 0.1 |
| NADH | 31.1 | 62.2 | 224.1 | 217.7 |

**Table S4**. Metabolites that could be secreted or overflowed during microbial methane oxidation. Moreover, a comparison was conducted with the metabolites predicted by iNAP 2.0.

| Metabolites that could be secreted or overflowed during microbial methane oxidation | Metabolites predicted from MT | Metabolites predicted from MT with magnetite amendment | Metabolites predicted from MT with siderite amendment |
| --- | --- | --- | --- |
| Methanol | 4-Hydroxybenzoate | 4-Hydroxybenzoate | 4-Hydroxybenzoate |
| Formaldehyde | Citrate | 4-Hydroxybenzoate | Citrate |
| Formate | Fumarate | Citrate | Fumarate |
| $CO_2$ | Hydrogen | Fumarate | Hydrogen |
| Glycine | L-Arogenate | Hydrogen | L-Arogenate |
| Serine | L-Glutamate | L-Arogenate | L-Glutamate |
| Alanine | L-Lactate | L-Glutamate | L-Lactate |
| Pyruvate | L-Malate | L-Lactate | L-Malate |
| Acetate | L-Serine | L-Malate | L-Serine |
| Succinate | Methanethiol CH4S | L-Serine | Methanethiol CH4S |
| Malate | Phenylacetic acid | Methanethiol CH4S | Phenylacetic acid |
| Fumarate | Succinate | Methanol | Succinate |
| Citrate | | Phenylacetic acid | |
| Oxaloacetate | | Succinate | |
| $H_2$ | | | |
| Lactate | | | |
| Phenylacetic acid | | | |
| L-Arogenate | | | |
| L-Phenylalanine | | | |
| 4-Hydroxybenzoate | | | |
| Methanobactin | | | |
| Riboflavin | | | |
| methylmercaptan | | | |
| dimethyl sulfide | | | |
| quinone | | | |
| Glutamate | | | |

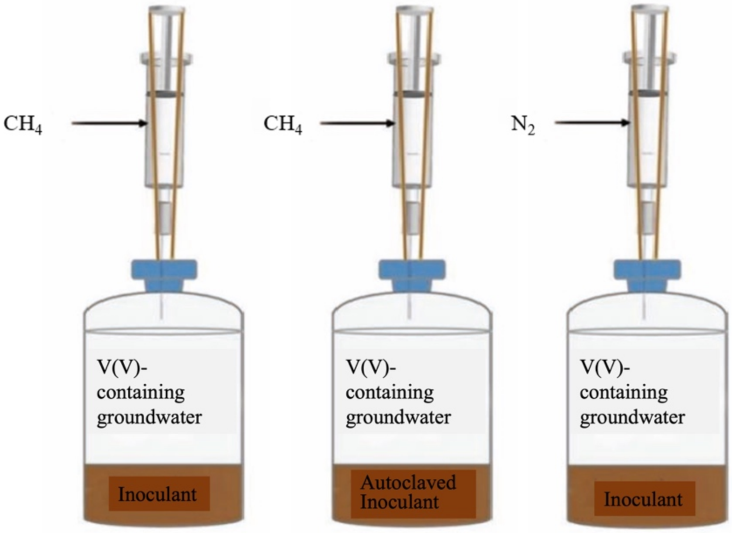


**Figure S1**. The schematic diagram of reactor setup.

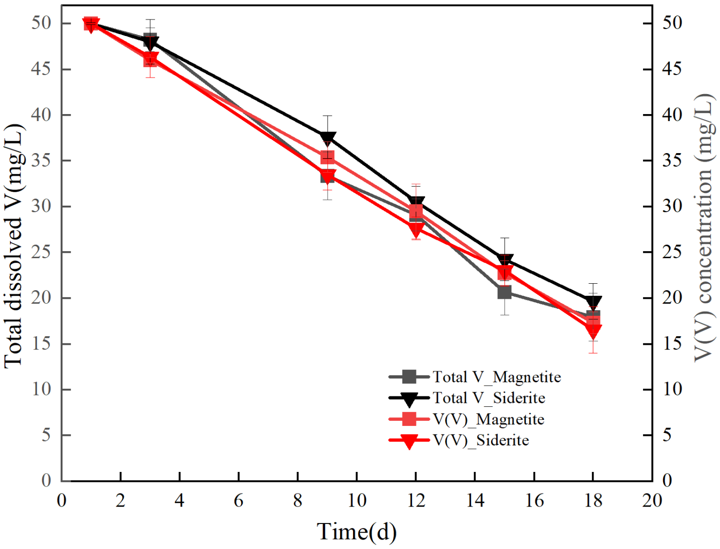


**Figure S2**. Total dissolved vanadium and V(V) in the reactors amended with magnetite and siderite, respectively.

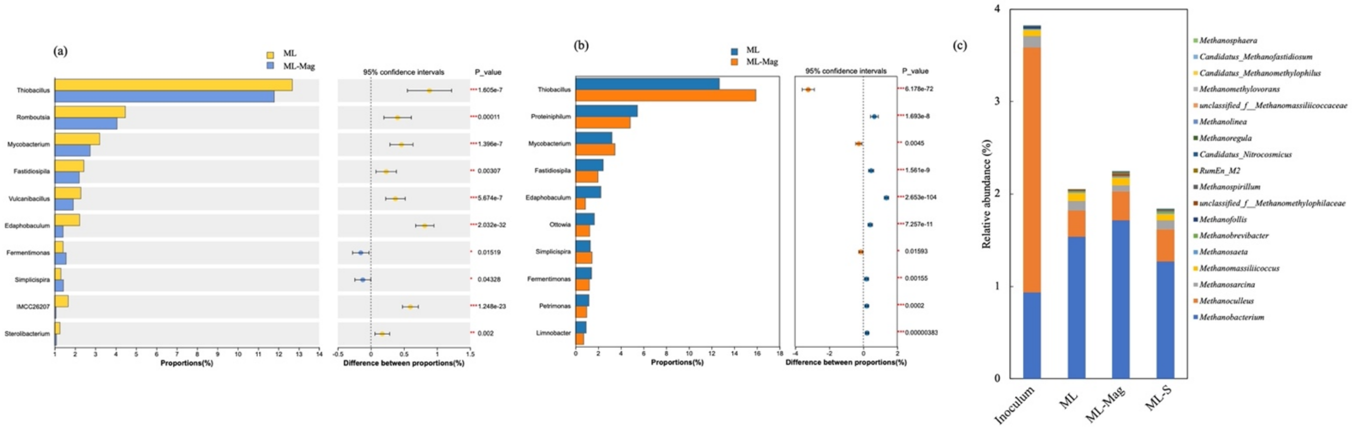


**Figure S3**. (a) Top 30 abundant microbial OTUs; Fisher’s exact test reveals microbial OTUs that were distinctly distributed in the inoculum and in reactors amended with iron minerals. (b) ML-Mag vs. ML; (c) ML-S vs. ML; (d) methane oxidation related archaea.

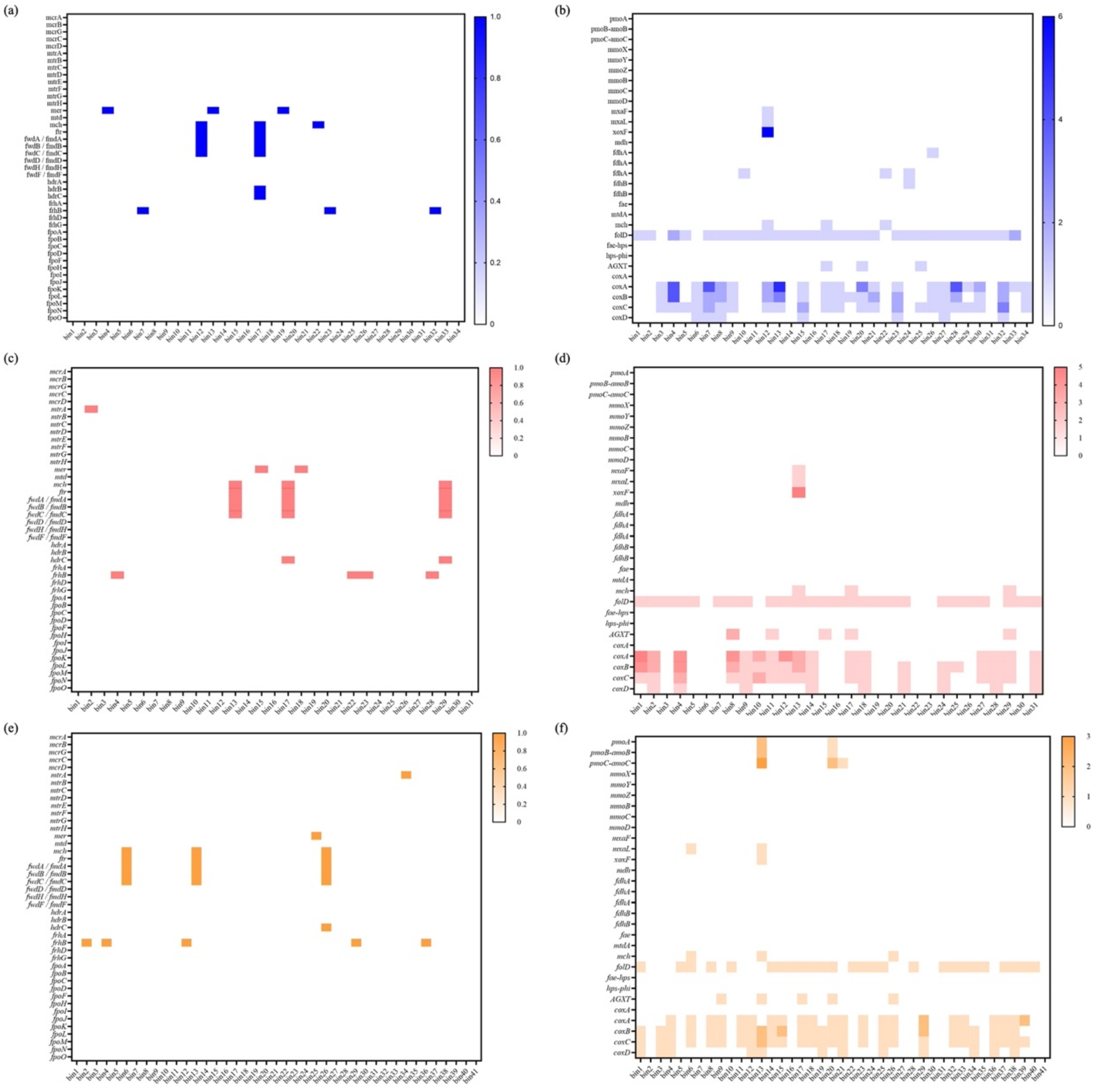


**Figure S4**. Functional genes affiliated with anaerobic methane oxidation (AOM) or aerobic methane oxidation. (a) AOM in ML; (b) Aerobic methane oxidation in ML; (c) AOM in ML-Mag; (d) Aerobic methane oxidation in ML-Mag; (e) AOM in ML-S; (f) Aerobic methane oxidation in ML-S.

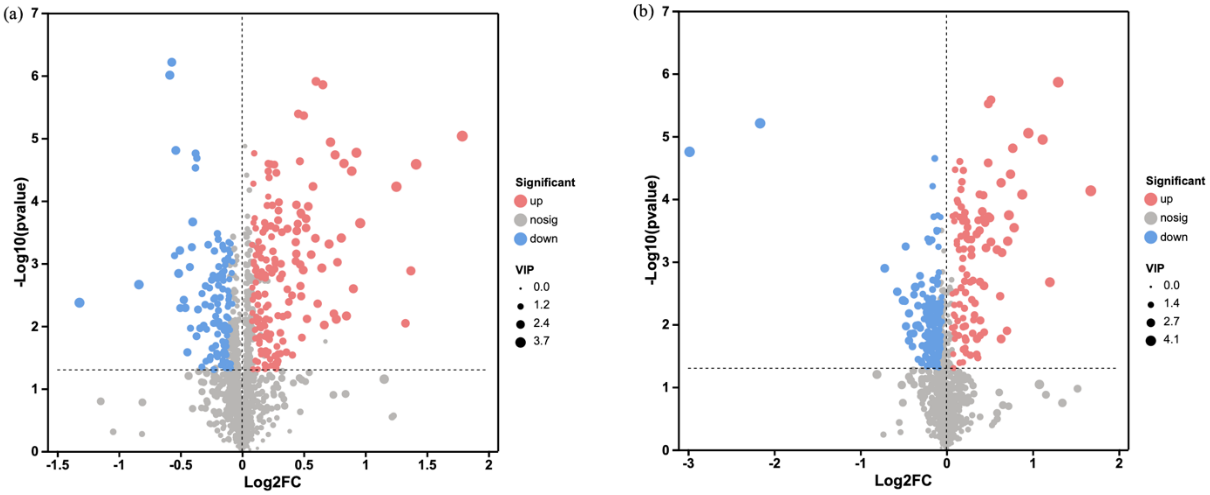


**Figure S5**. Metabolites in reactors that were significantly upregulated and downregulated relative to the inoculum. (a) ML-Mag vs. ML; (b) ML-S vs. ML.

### Reference


Rittmann, B.E. and McCarty, P.L. 2001. Environmental biotechnology: principles and applications.
